# AGO2 and AGO3 restrain RNA-directed DNA methylation to enable transcriptional recovery from heat stress

**DOI:** 10.64898/2026.12.10.772680

**Authors:** Jason Lynn, Jean-Sébastien Parent, Evan Ernst, Jonathan Cahn, Vijina Varapparambath, David Zimmerman, Samantha Blau, Harper Lowrey, Liam G. Spielmann, Joseph Simorowski, Uma Ramu, Robert A. Martienssen

**Author notes:** **Correspondence:** Robert A. Martienssen. J.C., UMR EGFV, Univ. Bordeaux, Bordeaux Sciences Agro, INRAE, ISVV, Villenave-d’Ornon, France. J.-S.P., Agriculture and Agri-Food Canada, Ottawa Research and Development Centre, Ottawa, ON K1A 0C6, Canada; and Department of Biology and Ottawa Institute of Systems Biology, Carleton University, Ottawa, ON K1S 5B6, Canada.

## Abstract

In plants, a small RNA can act transiently through post-transcriptional repression or heritably through RNA-directed DNA methylation (RdDM), and which outcome follows is set by the ARGONAUTE (AGO) protein that loads it. AGO2 and AGO3 bind siRNAs that overlap the loci targeted by RdDM and are loaded in the same cytoplasmic compartment as AGO4, yet what the two paralogs do together has remained unresolved because in *Arabidopsis thaliana* they are tandem duplicates in full linkage. Using CRISPR-Cas9 we generated *ago2 ago3* double mutants and found that both paralogs are required for thermotolerance to moderately high temperature. Double mutants showed reduced survival and defects in shoot apical meristem identity, and the transcriptional resetting that normally follows the stress failed, leaving genes actively held in a stress-responsive state through recovery. Neither single mutant was affected, and disrupting RdDM restored survival, development and gene expression. Unstressed *ago2 ago3* already accumulated elevated 24-nt siRNA, and AGO4 immunoprecipitation recovered more 24-nt siRNA carrying the 5′-adenosine signature of Pol IV, indicating that AGO2 and AGO3 share substrate with AGO4. Heat suppresses RdDM and collapses the 24-nt siRNA pool in wild type, whereas *ago2 ago3* retains non-CG methylation through heat and carries excess CHG methylation into recovery. Transposable elements are misregulated in heat-stressed *ago2 ago3*, and genes that fail to reset are enriched for misregulated elements in close proximity. These results suggest that AGO2 and AGO3 compete with AGO4 for siRNA, and that aberrant loading leaves an ectopic chromatin state that prevents the stress program from being reset during recovery.

## Introduction

ARGONAUTE (AGO) proteins are the conserved effectors of RNA interference (RNAi), silencing target genes through small RNA (sRNA)-mediated cleavage, translational repression or chromatin modification. *Arabidopsis thaliana* encodes ten AGOs that fall into three clades, AGO1/5/10, AGO2/3/7 and AGO4/6/8/9, whose distinct functions have been extensively studied over the past three decades (Vaucheret and Voinnet, 2024; Martin-Merchan et al., 2023). AGO1 binds 21-nt microRNA (miRNA) with a 5’ uridine and silences target mRNA post-transcriptionally. AGO4, AGO6 and AGO9 bind 24-nt small interfering RNA (siRNA) with a 5’ adenine from transposable elements (TEs) and heterochromatic repeats to direct DNA methylation at complementary loci in cis and in trans through RNA-directed DNA methylation (RdDM) (Mi et al., 2008; Havecker et al., 2010; Law and Jacobsen, 2010). AGO2 and AGO3 are tandem duplicate paralogs associated with environmental perception and response. AGO2 acts in antiviral and antibacterial immunity and is induced by nutrient deficiency and genotoxic stress while AGO3 is induced by salinity, and both are induced by systemic acquired resistance (Harvey et al., 2011; Zhang et al., 2011; Wei et al., 2012; Zhang et al., 2016; Ando et al., 2021). The two paralogs are thought to have diverged in function, since AGO3 fails to complement *ago2-1* in antiviral defense, and the genes differ markedly in expression pattern (Zhang et al., 2016; Jullien et al., 2020). Yet both bind siRNAs that overlap with RdDM-targeted loci, despite acting in post-transcriptional gene silencing (PTGS). More than 60% of the loci enriched for AGO3-bound 24-nt siRNAs are identical to those of AGO4, and AGO3 expressed from the *AGO4* promoter partially complements the methylation defect of *ago4-1* (Zhang et al., 2016; Jullien et al., 2020), while roughly a third of AGO2-bound siRNAs are derived from intergenic regions, TEs and repeats (Zhang et al., 2016). The two silencing modes may therefore overlap in the sRNA substrate they require despite participating in different RNAi pathways.

PTGS cleaves a transcript or represses its translation, and its effect lasts only as long as that transcript and the guide that targeted it, whereas RdDM acts to inhibit transcription directly, leaving a chromatin state that outlives the inducing siRNA. In RdDM, 24-nt siRNA generated by RNA polymerase IV at TEs and repeats are loaded into AGO4 in the cytoplasm and imported into the nucleus. The loaded complex base pairs with nascent RNA polymerase V transcripts, which requires the SWI/SNF-like chromatin remodeler DRD1, and recruits DRM2 to methylate the locus, predominantly in the CHH and CHG contexts, which is reinforced at heterochromatin by CMT2 and CMT3 (Kanno et al., 2004; Du et al., 2012; Ye et al., 2012; Zemach et al., 2013; Matzke and Mosher, 2014). Because AGO4 loading occurs in the cytoplasm where AGO2 and AGO3 also accumulate, the chromatin pathway takes up its guides in a compartment it shares with effectors of another clade (Ye et al., 2012; Jullien et al., 2020; Oliver and Martinez, 2022). Whether such competition exists and the extent to which it affects the RdDM pathway has not been evaluated.

Environmental stress alters both the composition of the sRNA pool and the chromatin that RdDM maintains and is therefore a critical period for RNAi fidelity. Heat is an acute case, suppressing siRNA biogenesis and the methylation that depends on it while *AGO2* and *AGO3* are induced (Zhong et al., 2013; Nguyen et al., 2025). Heat stress induces heat shock transcription factors and alters the expression of thousands of genes, enacting acclimation programs and repressing growth (Lämke and Bäurle, 2017). Heat stress also reorganizes chromatin on a genome-wide scale, releasing silencing at repetitive elements and decondensing heterochromatin (Pecinka et al., 2010; Tittel-Elmer et al., 2010). Recovery requires the active resetting of both the stress program and the chromatin state it left behind, including a reassembly of heterochromatin that depends on AGO4 (Yang et al., 2023). Because TEs influence the expression of the genes they sit beside (Lippman et al., 2004; Deneweth et al., 2022), how the sRNA pool is allocated across this window may affect not only which elements are silenced but also the expression of the genes adjacent to them.

AGO2 and AGO3 are therefore positioned to affect RdDM because they have overlapping siRNA binding, are loaded in the cytoplasm, and heat induces them when the RdDM pathway is suppressed. Whether they do so can only be determined by removing both paralogs at once, which has not been possible because *AGO2* and *AGO3* are fully linked on chromosome 1 and a double mutant cannot be recovered genetically. Here, we used CRISPR-Cas9 to generate *ago2 ago3* double mutants and investigated the combined roles of AGO2 and AGO3 during heat stress and recovery, as well as their functional interactions with the RdDM pathway.

## Results

### AGO2 and AGO3 act redundantly in thermotolerance to promote survival and protect meristem identity during heat stress

*AGO2* and *AGO3* are tandemly duplicated paralogs on chromosome 1 separated by 2.9 kb, preventing the generation of the double mutant by recombining independent single mutant alleles (Extended Data Fig. 1a). To address this gap, we used CRISPR-Cas9 to target the first exon of *AGO3* in the well-characterized *ago2-1* T-DNA insertion background (Lobbes et al., 2006; Harvey et al., 2011; Wang et al., 2011; Zhang et al., 2016; Jullien et al., 2020). We recovered two independent frameshift alleles, *ago2-1 ago3cr-1* (“*ago23-1*”) and *ago2-1 ago3cr-2* (“*ago23-2*”), and a third allele carrying an in-frame deletion, *ago2-1 ago3cr-3* (“*ago23-3*”; Extended Data Fig. 1b). We performed western blotting using native antibodies against AGO2 and AGO3 and determined that these proteins were undetectable in *ago23-1* (Extended Data Fig. 1d). We then subjected these lines to a thermotolerance to moderately high temperature assay (TMHT) where seven-day old seedlings are exposed to five days at non-lethal elevated temperature (35°C) followed by a seven-day recovery period at 22°C. All genotypes germinated and grew normally with no obvious morphological or survival defects at 22°C. However, the average survival of both frameshift double mutants was reduced to 40.0 ± 11.4% in *ago23-1* and 31.8 ± 12.2% in *ago23-2* after exposure to TMHT. *ago23-3*, which has an in-frame deletion of a single serine, retained thermotolerance relative to both frameshift alleles, surviving at 95.5% and not differing detectably from wild type (*P* = 0.18; Extended Data Fig. 1e). Wild type Col-0, *ago2-1*, and *ago3-3* mutants were unaffected, surviving at 97.4%, 98.5% and 98.1% respectively (Fig. 1a-c and Supplementary Table 2). Transgenic over-expression of either *AGO2* or *AGO3* in the *ago23-1* background restored survival to wild-type levels, at 94.0% and 98.9% respectively (Fig. 1b), indicating that these two paralogs are redundant to confer thermotolerance.

**Figure 1.**
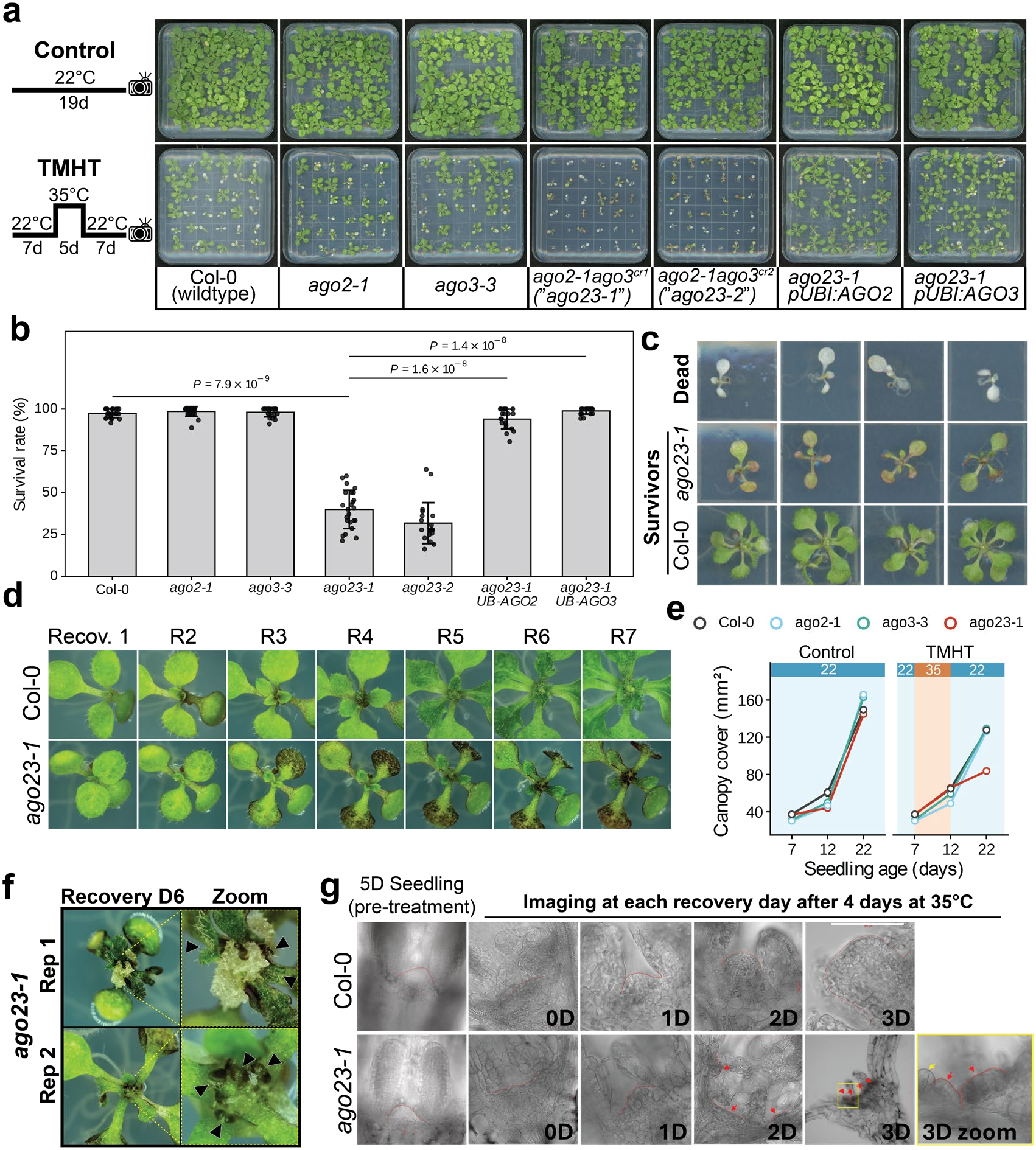
AGO2 and AGO3 are required for thermotolerance. **a**, Representative seedlings on agar plates under control conditions (22°C, 19d) or thermotolerance to moderately high temperature (TMHT) treatment (7d at 22°C, 5d at 35°C, 7d at 22°C). **b**, Average survival rates from TMHT experiments. Each data point is one plate of 36 seedlings; bars show mean ± s.d. Mean survival and number of plates: Col-0 97.4% (*n* = 24), *ago2-1* 98.5% (*n* = 20), *ago3-3* 98.1% (*n* = 20), *ago23-1* 40.0% (*n* = 24), *ago23-2* 31.8% (*n* = 20), *ago23-1* UB-AGO2 94.0% (*n* = 20), *ago23-1* UB-AGO3 98.9% (*n* = 20). Two-sided Wilcoxon rank-sum against *ago23-1*, Benjamini-Hochberg adjusted across the three comparisons shown: Col-0 *P* = 7.9 × 10^−9^, UB-AGO2 *P* = 1.6 × 10^−8^, UB-AGO3 *P* = 1.4 × 10^−8^. **c**, Representative dead and surviving seedlings after TMHT. **d**, Daily images of individual Col-0 and *ago23-1* rosettes over recovery days 1-7. Col-0 resumes growth and bolts by day 5; *ago23-1* remains arrested and accumulates anthocyanin. **e**, Canopy cover across the time course, mean ± s.e.m., *n* = 4 plates of 36 seedlings. Bars above the panel indicate growth temperature. **f**, Example surviving *ago23-1* plants at recovery day 6, showing ectopic callus with emergent leaf pairs (arrowheads). **g**, Dissected shoot apices of Col-0 and *ago23-1* before treatment and at recovery days 0-3, with the meristem(s) outlined in red. Scale bar = 500 µm.

We followed the survivors by tracking individual plants during and after the seven-day recovery period and found that *ago23-1* accumulated anthocyanin and failed to resume development, remaining arrested for the duration of recovery whereas wild type and the single mutants resumed growth and bolted within five days (Fig. 1d,e). Surviving *ago23-1* plants produced ectopic callus and initiated new shoots (Fig. 1f), with their apices containing multiple meristems in place of the single organized shoot apical meristem (SAM) of wild type, indicating disrupted control of meristem identity (Fig. 1g and Extended Data Fig. 2a). The ectopic meristems appeared in nine of eleven dissected surviving *ago23-1* plants and were morphologically distinct, appearing flatter and wider than the SAM while all other genotypes maintained a single SAM (Extended Data Fig. 2b-d and Supplementary Table 3). Together, these results highlight a novel redundancy for AGO2 and AGO3 in thermotolerance where either paralog is sufficient for survival from prolonged heat stress and for protecting shoot apical meristem identity.

### Thermosensitivity in *ago23-1* requires RNA-directed DNA methylation

Small RNA sorting among AGO proteins is strongly influenced by the identity of the 5′ terminal nucleotide, and AGO2, AGO3 and AGO4 all show a bias for a 5′ adenosine (Mi et al., 2008; Frank et al., 2012; Zhang et al., 2016; Jullien et al., 2020). While AGO2 and AGO3 are known to mainly participate in RNAi, both have been shown to act in RdDM (Pontier et al., 2012; Zhang et al., 2016). We therefore reasoned that removing AGO2 and AGO3 may leave more of the siRNA pool available to RdDM and that the thermosensitivity phenotype might consequently depend on RdDM itself. To test this, we disrupted RdDM at three key steps of the pathway in the *ago23-1* background by introducing *rdr2-1*, affecting 24-nt siRNA biogenesis, *drd1-1*, disabling chromatin remodeling upstream of Pol V, and *ago4-5 ago6-2 ago9-2* (*ago469*), eliminating effector loading by the partially redundant AGO4 clade. Loss of RdDM alone did not largely affect thermotolerance, with *drd1-1* and the *ago469* triple mutant surviving at wild-type levels (98.0% and 98.3%; *P* = 0.33 and *P* = 0.15 against Col-0) and *rdr2-1* showing a moderate reduction in survival (86.6%). Disrupting any of these steps in *ago23-1* rescued the survival defect, raising survival from 40.0% to 81.3% in *ago23-1 drd1-1*, to 91.1% in *ago23-1 rdr2-1* and to 99.0% in *ago23469* (Fig. 2a and Extended Data Fig. 3a). The moderate *rdr2-1* defect was itself relieved in the double mutant, indicating that the two lesions suppress one another. In addition, the heat-dependent meristem proliferation observed in *ago23-1* is absent from *ago23-1 drd1-1* (Extended Data Fig. 2a-c). These results suggest that RdDM is ectopically engaged in the absence of AGO2 and AGO3, and that the two paralogs normally prevent that engagement.

**Figure 2.**
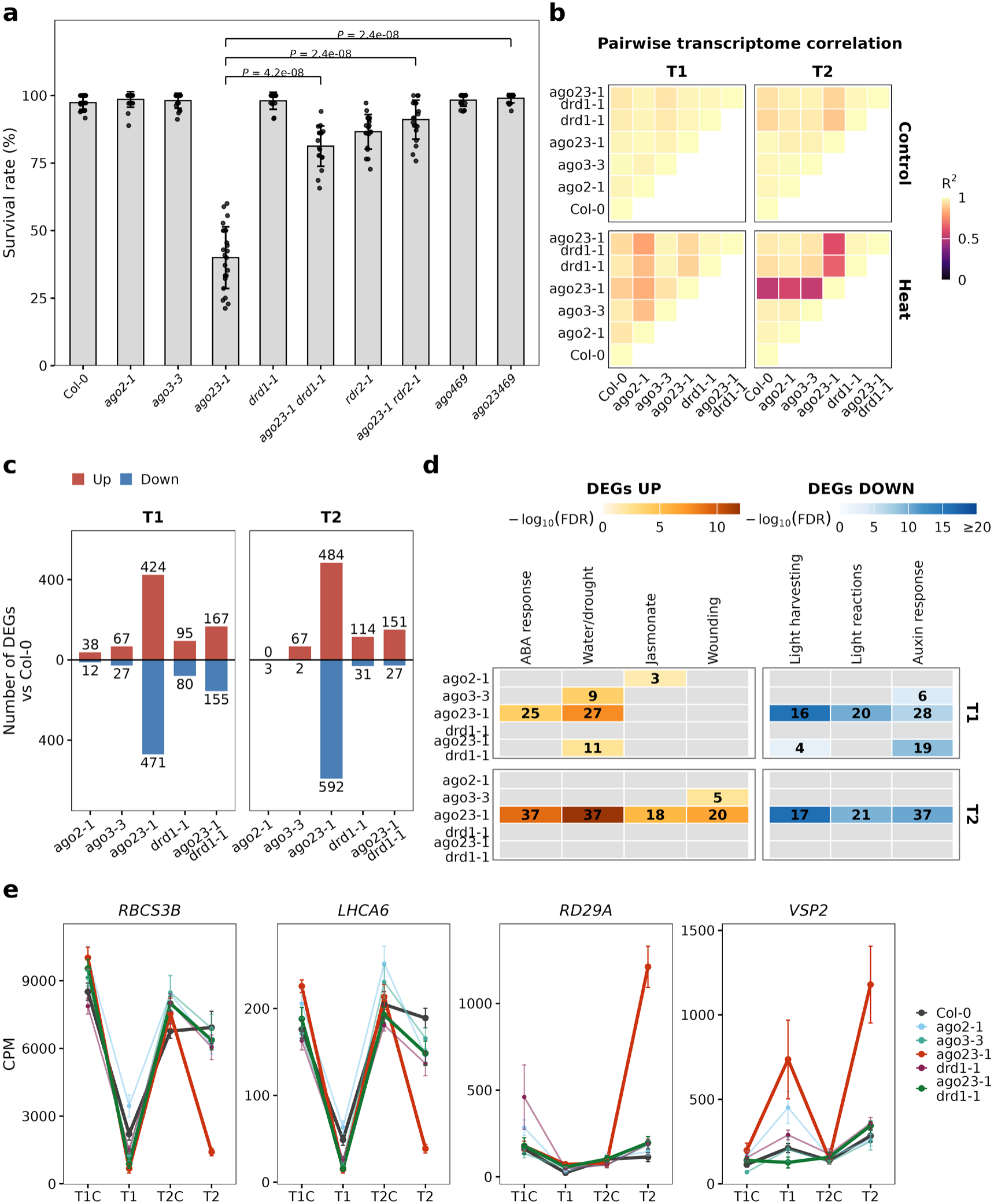
RNA-directed DNA methylation is required for thermosensitivity and heat-dependent transcriptional defects in *ago23-1*. **a**, Survival after TMHT for the RdDM epistasis series. Each point is one plate of 36 seedlings; bars show mean ± s.d. Mean survival and number of plates: Col-0 97.4% (*n* = 24), *ago2-1* 98.5% (*n* = 20), *ago3-3* 98.1% (*n* = 20), *ago23-1* 40.0% (*n* = 24), *drd1-1* 98.0% (*n* = 13), *ago23-1 drd1-1* 81.3% (*n* = 18), *rdr2-1* 86.6% (*n* = 20), *ago23-1 rdr2-1* 91.1% (*n* = 20), *ago469* 98.3% (*n* = 20), *ago23469* 99.0% (*n* = 20). Brackets give two-sided Wilcoxon rank-sum against *ago23-1*, Benjamini-Hochberg adjusted across the three rescue comparisons: *ago23-1 drd1-1 P* = 4.2 × 10^−8^, *ago23-1 rdr2-1 P* = 2.4 × 10^−8^, *ago23469 P* = 2.4 × 10^−8^. Against Col-0 the RdDM single mutants are unaffected (*drd1-1 P* = 0.33, *ago469 P* = 0.15) while *rdr2-1* is modestly reduced (*P* = 1.7 × 10^−7^). **b**, Pairwise correlation of transcriptomes across genotypes and timepoints. **c**, Differentially expressed genes (FDR < 0.05 and |log_2_ fold change| ≥ 2) relative to Col-0 during heat (T1) and after recovery (T2). **d**, Functional enrichment of DEGs versus Col-0 during heat stress (T1) and after recovery (T2). **e,** Examples of expression levels for stress response genes that show persistent downregulation (*RBCS3B* and *LHCA6*) and upregulation (*RD29A* and *VSP2*) across all genotypes.

### DRD1-dependent persistent mis-regulation of gene expression maintains stress-responsive programs in *ago23-1* during recovery

To determine how heat stress affects the transcriptional response in *ago23-1* we sequenced mRNA from all six genotypes during heat and after recovery alongside matched controls grown at 22°C. The transcriptomes of all six genotypes were tightly correlated with one another in unstressed controls, and *ago23-1* showed differential gene expression from wild type at only 38 genes at T1C and 85 at T2C (Fig. 2b and Extended Data Fig. 3c). Transcriptional correlations between *ago23-1* and the other genotypes were substantially reduced at T2 but were restored in *ago23-1 drd1-1*, indicating that a functional RdDM pathway in the absence of AGO2 and AGO3 produces the heat-induced ectopic transcriptional program (Fig. 2b).

The pattern of gene expression suggests that the failure in *ago23-1* mostly affected the recovery phase rather than the initial response to heat stress. Every genotype mounted a heat response of comparable magnitude, with *ago23-1* appearing somewhat stronger, indicating that the mutant senses and responds to heat (Extended Data Fig. 3d-f). While the other genotypes returned to a transcriptional state resembling their age-matched unstressed controls during recovery, *ago23-1* did not, with 1,076 differentially expressed genes (DEGs) compared to Col-0 (Fig. 2c; Extended Data Fig. 3d). During heat, every genotype shifted its heat-responsive genes to a comparable degree, whereas at recovery, only *ago23-1* remained displaced from the other genotypes (Extended Data Fig. 4a,b). Of the unique *ago23-1* heat-induced DEGs (T1 vs Col-0), 684 were persistently upregulated and 400 persistently downregulated at recovery (Extended Data Fig. 4c-e). Neither single mutant behaved this way, showing persistent downregulation at only nine genes in *ago2-1* and at three in *ago3-3*, indicating that the two paralogs are redundant for transcriptional resolution of heat-repressed genes. Loss of DRD1 resolved 95% of the persistent mis-expression in *ago23-1*, leaving only 54 of the 1,076 genes differentially expressed at recovery (Supplementary Table 4).

To understand the functional relevance of these misregulated genes, we tested each set for Gene Ontology (GO) term enrichment. Persistently upregulated genes were enriched for abscisic acid response, water-deprivation response, jasmonate signaling, and wounding, and included the known stress markers *RD29A* and *VSP2* which were highly upregulated in *ago23-1* after recovery (Fig. 2d,e). Persistently downregulated genes were enriched for light harvesting, photosynthetic light reactions and auxin response, and included *RBCS3B* and *LHCA6* (Fig. 2d,e and Supplementary Table 5). Enrichment in either direction was confined to *ago23-1* and required DRD1. Heat therefore leaves *ago23-1* engaged in a persistent stress response that it cannot recover from in the presence of the RdDM pathway.

### AGO2 and AGO3 restrict the supply of 24-nt siRNA to AGO4

If what changes in *ago23-1* is the supply of loadable small RNA into RdDM then we expect to see ectopic DRD1-dependent small RNA clusters unique to *ago23-1*. We performed total small RNA sequencing across the time course and observed that *ago23-1* has increased expression of siRNA at T1C (Figure 3a and Extended Data Fig. 5a). Neither *ago2-1* nor *ago3-3* alone reproduced the effect (Extended Data Fig. 5a,b). The proportion of 24-nt siRNA clusters carrying a 5′ adenosine rose from 52.0% in wild type to 62.4% in *ago23-1* at T1C, suggesting that additional 5′-A siRNAs were stabilized by AGO4. In the same libraries, the 5′-A proportion among 21-nt siRNAs fell at all timepoints and was strongest during heat, falling from 84.5% in wild type to 53.5% in *ago23-1*, which is expected because AGO2 predominantly binds and stabilizes 5′-A, 21-nt species (Extended Data Fig. 5c).

**Figure 3.**
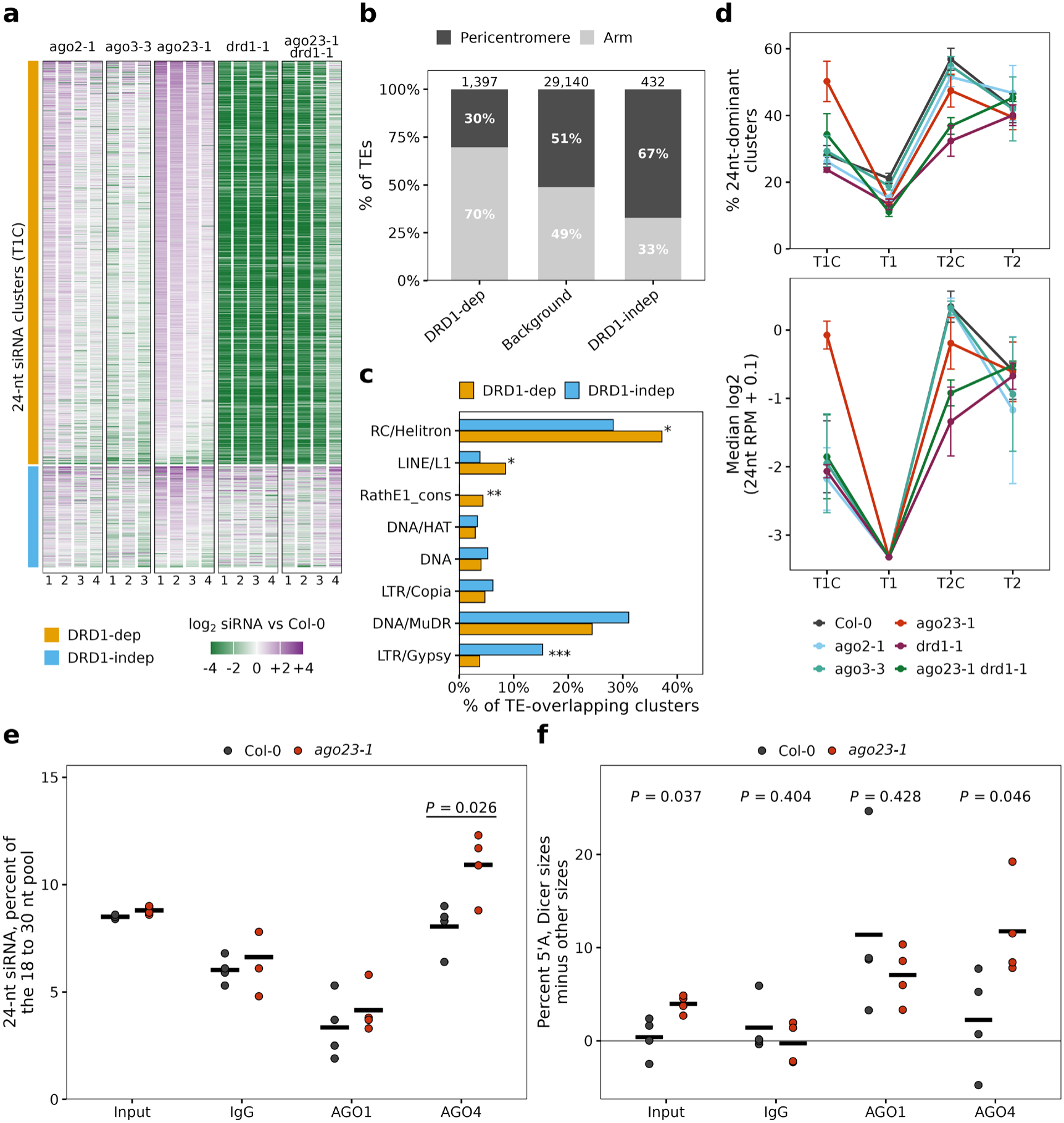
*ago23-1* gains ectopic siRNA. **a**, 24-nt-dominant siRNA clusters grouped by their dependence on DRD1 versus Col-0 at T1 Control, showing DRD1-dependent (1,288) and DRD1-independent (325) clusters in yellow and blue, respectively. 93.4% of DRD1-dependent clusters were elevated in *ago23-1* with a median log2 fold change of +0.82 relative to Col-0, *P* = 2.3 × 10^−183^. Medians for the other genotypes were +0.45 (*ago2-1*), −0.18 (*ago3-3*), −4.06 (*drd1-1*) and −2.46 (*ago23-1 drd1-1*). Each column is a biological replicate. **b**, Chromosomal distribution of TEs overlapping DRD1-dependent and DRD1-independent siRNA clusters. **c**, TE superfamily composition of DRD1-dependent vs DRD1-independent siRNA clusters. RC/Helitron 37.2% versus 28.2% (BH-adjusted *P* = 0.039), LINE/L1 8.5% versus 3.8% (*P* = 0.039), LTR/Gypsy 3.8% versus 15.3% (*P* = 1.6 × 10^−7^). RathE1_cons is present at 4.4% of DRD1-dependent clusters and absent from the DRD1-independent set (0 of 209). **d**, 24-nt siRNA cluster composition and expression across the time course. The proportion of 24-nt-dominant clusters (top) was 50.2% in *ago23-1* at T1C against 23.7 to 34.3% in the other five genotypes and fell to 11.1 to 21.1% in all six at T1. Cluster expression (bottom) was higher in *ago23-1* than in the other genotypes at T1C and dropped in every genotype during heat. **e**, 24-nt siRNAs as a percentage of the 18 to 30 nt pool, in each pulldown and in input. AGO4-bound 24-nt siRNA rises in AGO4 from 8.05% in Col-0 to 10.93% in *ago23-1* (Welch *P* = 0.026). **f**, 5′-adenosine enrichment among 21 to 24 nt reads relative to reads of other sizes, by pulldown. It rises in AGO4 (+9.51 points, *P* = 0.046) but not in IgG (−1.70, *P* = 0.404) or AGO1 (−4.33, *P* = 0.428). Panels **e** and **f** show the same four pulldowns in the same order, four biological replicates per genotype shown individually with the mean as a crossbar.

If RdDM were ectopically engaged in *ago23-1*, the loci involved should resemble canonical RdDM targets. Grouping 24-nt-dominant siRNA clusters by their behavior across genotypes identified 1,288 DRD1-dependent clusters, defined by loss of expression in *drd1-1* relative to Col-0, and 325 clusters elevated independently of DRD1 (Fig. 3a and Supplementary Table 9). The DRD1-dependent clusters predominantly overlapped transposable elements on the chromosome arms, whereas the DRD1-independent clusters were largely pericentromeric (Fig. 3b). DRD1-dependent clusters were enriched for RC/Helitron and LINE/L1 and strongly depleted of LTR/Gypsy (Fig. 3c and Extended Data Fig. 5d). While clusters whose dominant output was 24-nt siRNA showed the highest increase in expression levels in *ago23-1* versus Col-0, 21-, 22-, and 23-nt dominant clusters also showed increased expression (Extended Data Fig. 5e). The elevation was largely confined to T1C, where half of all clusters were 24-nt-dominant in *ago23-1* against a quarter to a third in every other genotype and 82% carried detectable 24-nt small RNA against 55 to 61% elsewhere (Fig. 3d and Extended Data Fig. 5b), indicating an altered RdDM state was detectable before the stress rather than being permanently elevated.

To determine if elevated small RNAs in *ago23-1* enter the RdDM pathway, we performed AGO4 immunoprecipitation (IP) from Col-0 and *ago23-1* at T1C and sequenced the associated small RNAs, alongside AGO1, IgG and input controls. Each antibody recovered the preferred substrate of its cognate AGO, with AGO1-IP recovering mostly 5’U 21-nt and AGO4-IP recovering 5’A 24-nt, while the mock and input showed no bias (Extended Data Fig. 5f). AGO4-associated small RNAs shifted toward 24-nt in *ago23-1*, rising from 8.05% to 10.93% of the 18 to 30 nt pool (*P* = 0.026) (Fig. 3e). The gain carried the canonical signature of Pol IV-derived siRNAs, with 5′-adenosine enrichment among 21 to 24 nt reads increasing in AGO4-IP (+9.51 points, *P* = 0.046) but not in IgG (−1.70, *P* = 0.404) or AGO1-IP (−4.33, *P* = 0.428) (Fig. 3f). The input libraries also rose, from 8.50% to 8.80%, consistent with the elevated 24-nt siRNA seen in the total small RNA libraries mentioned above, but the *ago23-1* versus Col-0 difference in the AGO4 pulldowns is 9.6-fold larger than the same difference in the input. AGO2-IP recovered a 21-nt 5′-A-rich population from *ago23-1* that was indistinguishable from wild type despite the absence of AGO2 protein. Therefore, the AGO2 libraries do not report AGO2 occupancy and are not interpreted here (Extended Data Fig. 5f). No individual siRNA cluster gained a disproportionate share of the AGO4 pool, indicating that the additional siRNA is not acquired at a distinct set of loci in *ago23-1*. Taken together, AGO2 and AGO3 normally limit how much 24-nt siRNA is loaded into AGO4.

### Heat suppresses RNA-directed DNA methylation at transposable elements

We next investigated the effects of heat exposure by analyzing DNA methylation using Oxford Nanopore long-read native DNA sequencing. Five days of heat suppressed non-CG methylation across all TEs in Col-0 while leaving CG methylation largely intact (Fig. 4a and Extended Data Fig. 6a). Averaged over TEs, CHH methylation fell by about a fifth of its baseline and CHG by an eighth, against little more than one percent for CG, and held for all nineteen TE superfamilies (Fig. 4b, Extended Data Fig 6a, b, and Supplementary Table 13). In contrast, protein-coding gene bodies are mostly devoid of non-CG methylation (1.0% CHH and 2.3% CHG against 14.8% CG in Col-0), and unlike TEs, they maintain methylation stably across contexts and timepoints independently of DRD1 (Extended Data Fig. 6a). We analyzed our RNA-seq data across the time course and found that heat reduced the expression of *DCL3*, *NRPE1*, *DRD1*, *DMS3* and *IDN2*, the segment that converts small RNAs into methylation, while *DRM2*, the methyltransferase itself, was unchanged in every genotype (Extended Data Fig. 6c). Several components upstream of *DCL3* were upregulated however, placing the break on the effector side of the pathway. In Col-0, the expression of the AGO genes moved in the same direction, with *AGO2* and *AGO3* induced by heat and *AGO4* modestly repressed, so heat shifts the balance between the AGO clades away from RdDM in wild-type plants (Extended Data Fig. 3b). The same reciprocal arrangement has been reported during systemic acquired resistance, where *AGO2* and *AGO3* are induced while *AGO4* and *AGO6* are repressed (Ando et al., 2021). These results indicate that prolonged heat stress suppresses the RdDM pathway.

**Figure 4.**
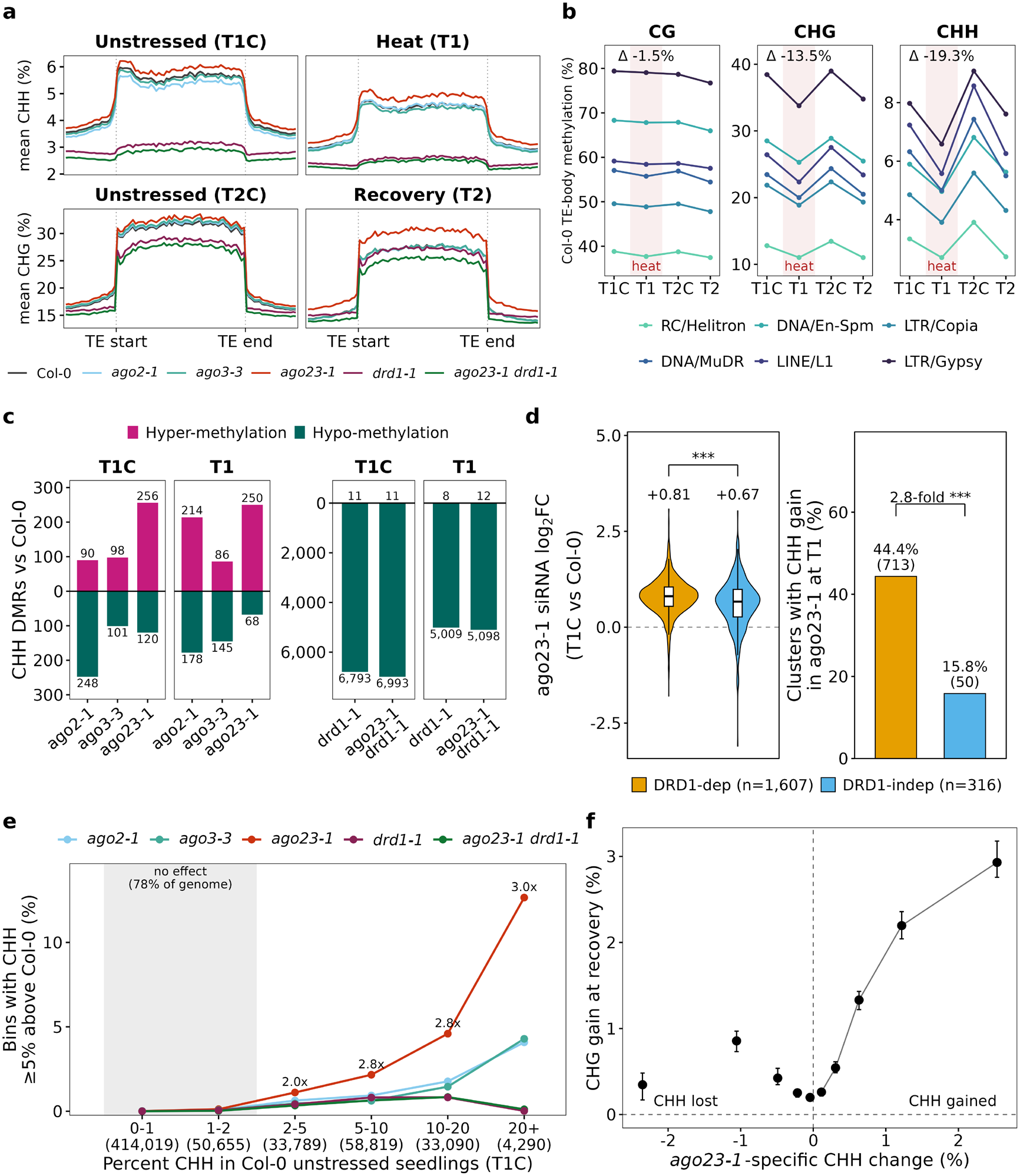
*ago23-1* gains non-CG methylation compared to wild type. **a**, Mean methylation across TE bodies in all genotypes, as CHH during heat and its age-matched control (T1C, T1; top) and CHG at recovery and its control (T2C, T2; bottom). *ago23-1* loses the least CHH during heat and separates from wild type in CHG only at recovery. **b**, Mean methylation levels in Col-0 in all contexts for six TE superfamilies. **c**, Counts of differentially methylated regions in the CHH context in all genotypes relative to Col-0 during heat stress (T1) and control (T1C). The y axis is split by group due to extreme hypo-methylation in DRD1 mutants. **d**, siRNA expression differences in *ago23-1* versus Col-0 and proportions of CHH methylation-gaining loci at DRD1-dependent and DRD1-independent siRNA clusters, 44.4% of 1,607 loci (713 clusters) against 15.8% of 316 loci (50 clusters) (2.8-fold enrichment; Fisher *P* = 2.7 × 10^−23^). **e**, Ectopic CHH gain in *ago23-1* against the Col-0 CHH level of the same locus. *ago23-1* produces more methylation at RdDM targets rather than de novo methylation at low or unmethylated loci. The single mutants mark the per-stratum floor, since methylation variance rises with the mean, and *ago23-1* is read against them rather than against zero. *drd1-1* and *ago23-1 drd1-1* stay at that floor throughout, so the gain requires DRD1. **f**, CHG methylation gain at recovery (T2) across deciles of *ago23-1*-specific CHH change (*n* = 23,628 TEs; 2,362-2,363 per decile). Error bars are 95% percentile bootstrap intervals of the median (2,000 resamples). Spearman’s *ρ* = 0.245, *P* = 1.6 × 10^−320^.

### ago23-1 retains non-CG methylation during heat at loci that are already RdDM-active

Despite the suppression of RdDM from heat, *ago23-1* retained more non-CG methylation than Col-0 and single mutants during heat stress. Across 23,628 annotated TEs, *ago23-1* had modest but consistently higher non-CG methylation relative to wild type at every timepoint (Fig. 4a; Extended Data Fig. 6b and Supplementary Table 10). At the same TEs that gain in *ago23-1*, *ago2-1* was mildly CHH-hypomethylated compared to unstressed plants, matching wild type only during heat itself, consistent with the role of AGO2 in RdDM at some TEs and intergenic repeats (Pontier et al., 2012). In contrast, *ago3-3* showed no consistent change compared to wild type (Extended Data Fig. 6b). Methylation therefore only rises when both paralogs are absent, suggesting that the gain reflects a limit on how much siRNA reaches the effector clade rather than the loss of AGO2 or AGO3 activity. *ago23-1* carried a few hundred CHH-differentially methylated regions (DMRs) relative to wild type and were strongly hyper-dominant before and during heat, with 256/376 total DMRs hyper methylated at T1C and 250/318 hypermethylated during heat (T1) (Fig. 4c, Extended Data Fig. 7a and Supplementary Dataset 2). As expected, *drd1-1* and *ago23-1 drd1-1* were instead strongly hypomethylated, with 6,804 and 7,004 CHH hypo-DMRs at T1C, and 5,017 and 5,110 CHH hypo-DMRs during heat (T1), respectively. We next asked how the ectopic siRNA in *ago23-1* related to its retention of methylation relative to wild type. We found that both DRD1-dependent and DRD1-independent clusters accumulated more siRNA in *ago23-1* than in Col-0, but they differed in whether that was accompanied by methylation increases, with 44.4% of DRD1-dependent clusters overlapping a CHH-gaining window against 15.8% of DRD1-independent clusters (Fig. 4d). Within DRD1-dependent clusters, the proportion gaining CHH was flat across the entire range of *ago23-1* siRNA levels, differing 0.96-fold between the highest and lowest deciles (Extended Data Fig. 7b), indicating that the amount of excess siRNA at a locus did not predict methylation gain. Methylation gain was instead confined to loci already carrying CHH in unstressed wild type, with essentially no *ago23-1* increase where CHH was below 2% in Col-0 (Fig. 4e). Measured on identical regions ranked by wild-type CHH, a proxy for how RdDM-active a region is before the stress, AGO4-bound 24-nt siRNA was higher in *ago23-1* at 65.8% of the most active regions against 45.2% for 21-nt, and CHH rose at 91.8% of them against 9.6% in *ago2-1*, 35.6% in *ago3-3* and 6.8% in *ago23-1 drd-1* (Extended Data Fig. 7c). Losing both paralogs therefore releases siRNA that the RdDM effector clade would not otherwise see, but where that siRNA targets loci for methylation is dependent on DRD1 and Pol V rather than by how much siRNA arrives.

### Loci gaining CHH methylation in *ago23-1* at T1 gain excess CHG methylation by recovery

To capture the broad, low-intensity CHH gain rather than only the called DMRs, we scanned 200-bp windows across every protein-coding gene and flanking 10 kb and identified DRD1-dependent CHH-gain windows, returning 22,654 windows at 10,193 genes (Methods; Supplementary Table 11). Three quarters of these windows fall within annotated TEs and only 5% lie in a protein-coding gene body with no TE sequence. The gains themselves are small, with a median CHH excess over Col-0 of 4.6% (Extended Data Fig. 7d). TE superfamilies overlapping CHH-gain windows mirror those of the DRD1-dependent siRNA clusters, being enriched for RC/Helitron and RathE1 elements and strongly depleted of LTR/Gypsy (Extended Data Fig. 7e and Supplementary Table 14). Since the windows are defined on methylation alone, that agreement is an independent indication that the ectopic methylation overlaps ectopic siRNA.

The CHH difference did not persist, however. At recovery the CHH DMR population changed direction from hyper-dominant during heat to predominantly hypo-dominant (Extended Data Fig. 7a), and TE CHH methylation rose from its heat low in every genotype except *ago23-1*, leaving the four DRD1-intact genotypes indistinguishable from one another (Extended Data Fig. 6b). The largest methylation difference at any timepoint was instead a CHG excess at recovery in *ago23-1*. This excess was modest and stable through the control and heat timepoints and then rose to +2.5% at recovery, roughly three times any earlier level (Fig. 4a). It was not spread evenly but scaled with how much CHH a TE had retained during heat, rising across deciles of the *ago23-1*-specific CHH change from +0.20% to +2.93% (Fig. 4f and Supplementary Table 12; Spearman’s *ρ* = 0.25). Heat therefore leaves *ago23-1* in a state wild type does not reach, a transient CHH excess during heat followed at recovery by a larger CHG excess at the same TEs.

### Persistent misregulation of gene expression in *ago23-1* requires DRD1, but the same methylation signature accompanies both directions of failure

Both the persistent misregulation of gene expression and the ectopic methylation are DRD1-dependent, which raises the question of whether they occur at the same places. Roughly a quarter of heat-responsive genes remained differentially expressed at recovery in *ago23-1*, while Col-0 and *ago23-1 drd1-1* resolved their heat responses almost completely (Extended Data Fig. 4c and Extended Data Fig. 8a,b). Applying the same criterion in each direction, we identified 561 genes that remained below Col-0 at recovery (“stuck-off”) and 438 that remained above Col-0 (“stuck-on”) (Methods; Supplementary Tables 6 and 7). Both classes matched wild type in the unstressed controls and departed from it only after heat (Fig. 5a and Extended Data Fig. 8c), and both were largely DRD1-dependent (Extended Data Fig. 8c,d). The two classes are functionally disjoint, with stuck-off genes enriched for photosynthesis and auxin response and stuck-on genes for water deprivation and abscisic acid response, sharing no enriched term (Extended Data Fig. 8e and Supplementary Table 8).

**Figure 5.**
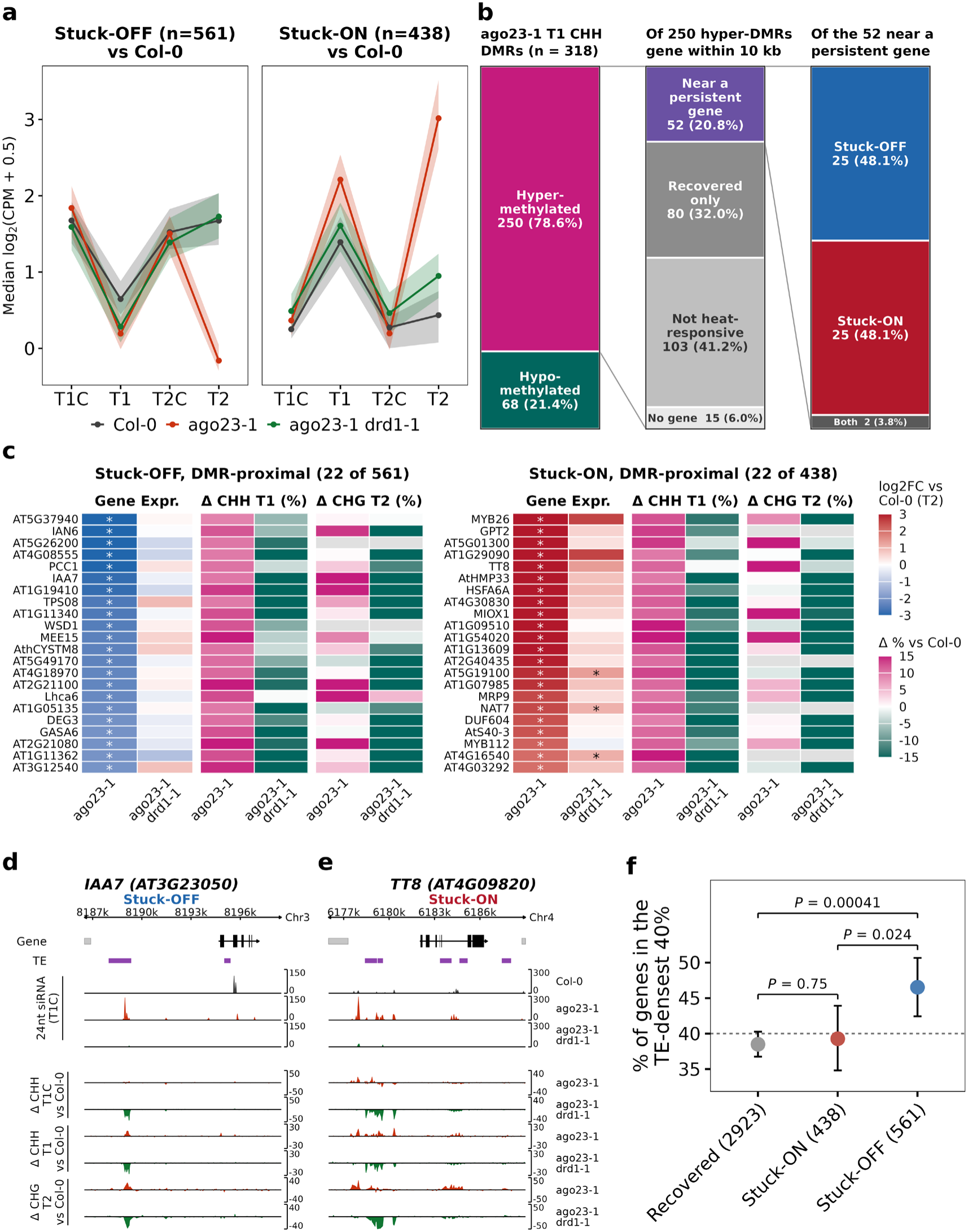
Ectopic DMRs record where RdDM acted but do not predict which genes fail to reset. **a**, Median log2 expression of the stuck-off (*n* = 561) and stuck-on (*n* = 438) classes across the time course in Col-0, *ago23-1* and *ago23-1 drd1-1*. Both classes match wild type in the unstressed controls and depart from it only after heat. Ribbons are bootstrap intervals on the median. **b**, Relationship between T1 DMRs and persistently misregulated genes in *ago23-1*. Of 318 CHH DMRs in *ago23-1* during heat, 250 are hypermethylated; of those, 52 lie within 10 kb of a persistently misexpressed gene, and those 52 divide evenly between the two classes (25 stuck-off, 25 stuck-on, 2 adjacent to both). **c**, Expression and methylation at the genes lying within 10 kb of a hypermethylated DMR, 22 from each class, ordered by the magnitude of their expression change. Gene expression is log_2_ fold change versus Col-0 at recovery; methylation columns are the difference from Col-0 in percentage points. Asterisks mark genes significantly different from Col-0. **d**,**e**, Two loci carrying the same methylation signature but persistently misexpressed in opposite directions: *IAA7*, persistently repressed, and *TT8*, persistently induced. Tracks show 24-nt siRNA at T1C and methylation differences from Col-0. **f**, Percentage of each gene expression class lying in the top 40% of TE dense regions. Stuck-off genes are enriched (1.21-fold, *P* = 0.0004) while stuck-on genes sit on the recovered baseline (1.02-fold, *P* = 0.75). Points are proportions with Wilson intervals; p values are Fisher, unadjusted under a significant global test.

We then asked whether the ectopic methylation predicts the genes that fail to recover. Of the 250 CHH hyper-DMRs in *ago23-1* at T1, 52 are within 10 kb of a persistently misexpressed gene, and these divided evenly between the classes, with 25 next to a stuck-off gene and 25 next to a stuck-on gene, and 2 next to both (Fig. 5b). A proximal CHH-gain locus was present at indistinguishable rates, 34.4% of stuck-off and 35.6% of stuck-on genes, and at those loci the two classes behaved alike, with CHG at recovery exceeding Col-0 at 82% and 76% of them. CHH-gain loci and proximal DMRs that overlap siRNA clusters are predominantly DRD1-dependent (Extended Data Fig. 9b), so siRNA accumulation and methylation gain act at the same places. In *ago23-1 drd1-1* the methylation was abolished rather than restored to wild type, yet gene expression returned to Col-0 levels (Extended Data Fig. 9c). The 44 genes lying within 10 kb of a hypermethylated DMR are shown individually in Fig. 5c, and in both classes the methylation signature is the same while the expression change runs in opposite directions. At *IAA7*, a negative regulator of auxin induced transcription that is persistently repressed at recovery, CHH rises during heat over an upstream 1.4 kb RC/Helitron element (ATREP4) that already carries substantial CHH in wild type. At *TT8*, a bHLH transcription factor that drives anthocyanin accumulation and is persistently upregulated at recovery, CHH rises over an adjacent TE as well. Both accumulate ectopic 24-nt siRNA, both gain CHG at recovery, and at both the loss of DRD1 removes the methylation while expression returns to Col-0 levels (Fig. 5d,e). The same apparent DRD1-dependent ectopic chromatin state accompanies persistent repression at one gene and persistent induction at another and therefore does not distinguish the types of genes that fail to recover.

### Ectopic DNA methylation records where RdDM acted rather than which genes failed to reset

Ectopic RdDM is therefore necessary for failure but does not specify its direction, and the position of the DMR relative to the gene is not what separates the classes that fail to recover. CHG at a gene’s own CHH-gain windows exceeded CHG at its remaining windows by a similar margin in all four classes (medians 4.1% to 3.2%; Kruskal-Wallis *P* = 0.91; Extended Data Fig. 9a), and the proportion of genes carrying a CHH-gain window within 10 kb was flat across stuck-off, stuck-on and recovered genes at 37.5%, 35.4% and 36.1%, against 32.5% of genes that never responded to heat (*P* = 0.065; Extended Data Fig. 9d). Since roughly a third of all gene neighborhoods carry such a window, proximity records where ectopic RdDM acted rather than which genes it silenced. The scale of the phenotype points the same way, because the misregulated genes move as coordinated programs that almost no DMR-proximal gene sits in. The downregulated photosynthesis program contains 2 DMR-proximal genes of 203 and the auxin primary-response program only 1 of 103, while both are almost wholly restored by loss of DRD1 (Extended Data Fig. 8f). A DMR on one gene in a hundred is unlikely to produce a coordinated shift across a whole program, nor its removal along with DRD1.

What differs between the classes is not whether a window lies nearby but how much CHG methylation it carries at recovery. CHG methylation at recovery was highest at stuck-off genes compared to genes that recovered (+0.156%, *P* = 0.005; Extended Data Fig. 9e), while stuck-on genes and genes that never responded to heat were indistinguishable from them (+0.038%, *P* = 0.83 and −0.024%, *P* = 0.35). The same comparison made using CHH separated no class from any other (Extended Data Fig. 9e). In addition to higher CHG methylation, TE content separates the stuck-off class, and unlike the methylation it is a fixed property of the locus. Measured in the 10 kb flanks of unstressed wild type, stuck-off genes have higher proximal TE density than stuck-on genes, which do not differ from genes that recovered (1.21-fold enrichment; Fig. 5f and Extended Data Fig. 9f). Genes that stay repressed therefore sit in locally TE-dense, more heterochromatic neighborhoods, which suggests local TE silencing rather than the DMR itself affects gene expression and raises the possibility that TE behavior affects genes differently depending on the chromatin context around them.

### TEs in *ago23-1* fail to reset after heat, reflecting persistently misregulated protein coding genes

Heat is known to affect the expression of TEs, which requires coordination between RdDM and RNAi to restrain their mobilization (Pecinka et al., 2010; Tittel-Elmer et al., 2010; Liu et al., 2021). Heat induced the expression of TEs in every genotype, raising the TE expression index by 1.26 log_2_ units in Col-0 but only 0.78 in *ago23-1*, while neither single mutant differed from wild type (genotype by heat interaction −0.487, *P* = 0.0011; Fig. 6a). Measured per TE, the slope relating the heat response in the mutant to that in Col-0 was 0.75 in *ago23-1* against 0.85 in *ago2-1* and 0.95 in *ago3-3* (Extended Data Fig. 10a), indicating that the reduction in TE expression is spread generally across the entire TE population and requires the loss of both paralogs.

**Figure 6.**
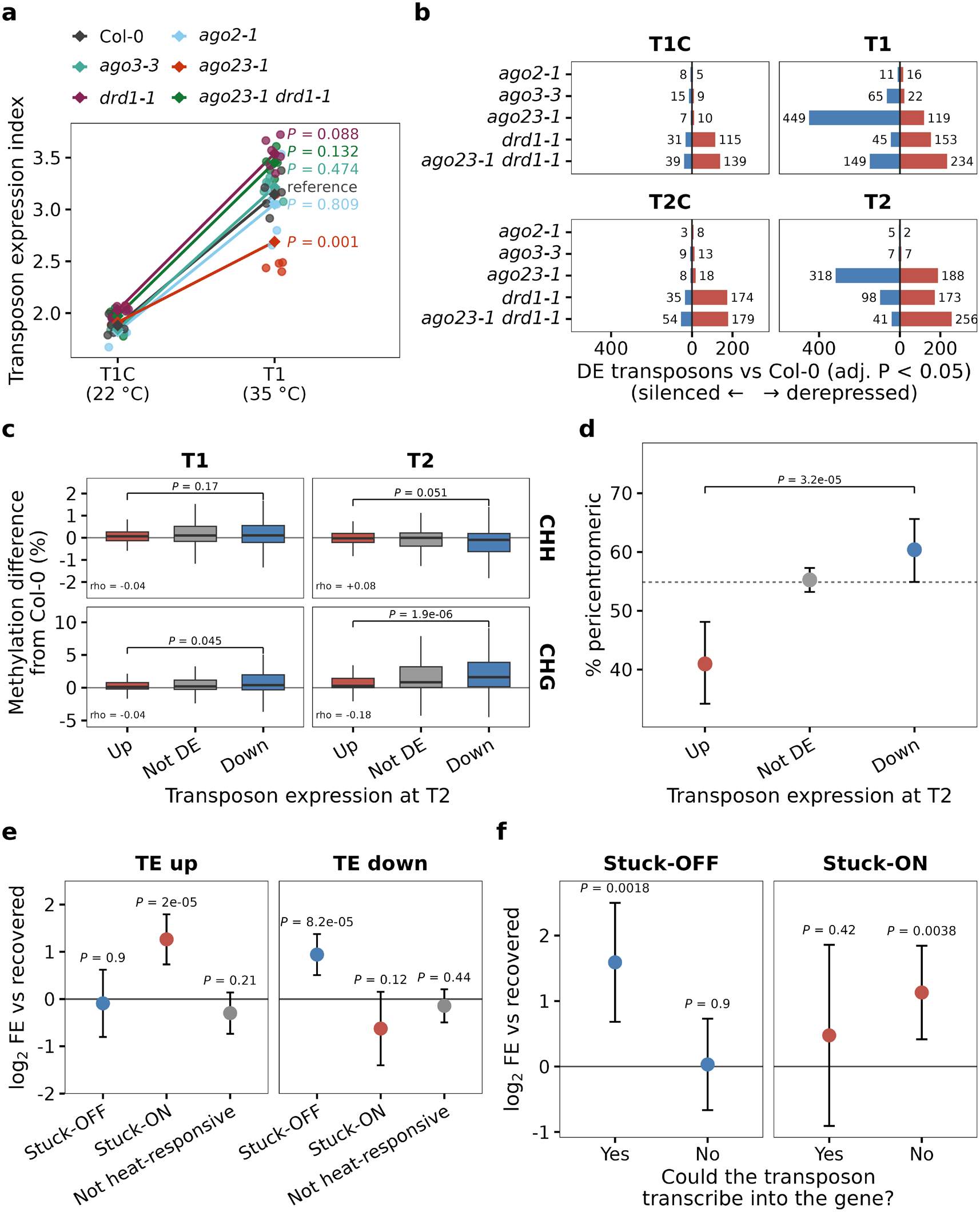
TEs fail to reset in *ago23-1*, and their behavior matches that of the genes beside them. **a**, Library-level TE expression index at T1C and T1, *n* = 69 libraries over the 3,492 of 31,189 annotated TEs that reach at least 5 normalized counts in at least 4 libraries. Heat induces TE expression in every genotype but is reduced in *ago23-1* (interaction −0.487, *P* = 0.001; omnibus *P* = 2.1 × 10^−5^). **b**, Differentially expressed TEs against Col-0 in each genotype at each timepoint (adj. *P* < 0.05, from the same 3,492 expressed TEs; 2,783 of these pass DESeq2 independent filtering at recovery and are testable), downregulated to the left and upregulated to the right. Each heat timepoint sits beside its own age-matched control. **c**, Methylation difference from Col-0 by TE expression class, *n* = 2,470 TEs, as a 2 × 2 of sequence context by timepoint. CHG is associated with downregulated TEs at T2 (*ρ* = −0.177, *P* = 9.4 × 10^−19^); CHH at either timepoint is not associated with TE expression at T2. **d**, Percentage of TEs lying within 4.5 Mb of a centromere. Downregulated TEs are enriched in the pericentromere (60.4%) and upregulated TEs depleted from it (41.0%) against 55.2% of all testable TEs. **e**, Fold enrichment, against genes that recovered, for having at least one TE within 10 kb moving in the given direction at recovery. Genes that stay induced sit near upregulated TEs (2.40-fold, *P* = 2.0 × 10^−5^) and genes that stay repressed near downregulated ones (1.92-fold, *P* = 8.2 × 10^−5^); the cross terms and genes that never responded to heat are at baseline. **f**, TE-gene configurations to test for readthrough double counting. The stuck-on enrichment is undiminished where readthrough cannot operate (2.19-fold, *P* = 0.004); the stuck-off enrichment is confined to the configuration in which a downregulated TE lies upstream of the gene on the same strand (1.02-fold otherwise, *P* = 0.90). Fisher throughout; Wald intervals on log fold enrichment.

The TE expression pattern behaved like gene expression in *ago23-1*, being triggered by heat, failing to resolve, and running in both directions. TE expression in *ago23-1* differed from Col-0 at 17 TEs at T1C (10 upregulated, 7 downregulated) and 26 at T2C (18 upregulated, 8 downregulated; Fig. 6b), against 568 during heat (T1; 119 upregulated, 449 downregulated) and 506 at recovery (T2; 188 upregulated, 318 downregulated). Of the 449 TEs downregulated during heat in *ago23-1* compared to Col-0, 156 remained downregulated at recovery (Fig. 6b and Supplementary Dataset 1). Neither single mutant showed more than a handful of differentially expressed TEs at any timepoint, whereas *drd1-1* and *ago23-1 drd1-1* were upregulated at every timepoint including both unstressed controls, so their TEs are released by the loss of RdDM itself while TEs in *ago23-1* are misregulated only once heat has been applied.

The persistent methylation difference graded the behavior of TEs in a way it did not grade the behavior of genes. Comparing each TE in *ago23-1* with Col-0 at the matched timepoint, CHG at recovery was related to TE expression at recovery (Spearman’s *ρ* = −0.177), with TEs downregulated in *ago23-1* gaining the most CHG and those upregulated gaining the least (medians 1.61%, 0.84% and 0.29% for downregulated, unchanged and upregulated elements). CHH showed no such relationship at either timepoint, so what tracks TE behavior is the methylation context rather than the time at which it was measured (Fig. 6c).

The two directions of failure occupied different genomic contexts. TEs downregulated in *ago23-1* at recovery were enriched in pericentromeric heterochromatin, with 60.4% lying within 4.5 Mb of a centromere, while upregulated TEs were depleted at 41.0%, versus 55.2% of all tested TEs (Fig. 6d). The same division appeared by TE family, with LTR/Gypsy enriched among the downregulated (1.44-fold) and depleted among the upregulated (0.44-fold), while LTR/Copia and DNA/Harbinger were enriched among the upregulated (Extended Data Fig. 10b). Loss of AGO2 and AGO3 therefore have opposite consequences for TEs in different chromatin compartments.

### The TE neighborhood distinguishes the two persistent gene classes

We then asked whether the direction in which a gene fails matches the behavior of the TEs around it. Genes that remained induced at recovery sat beside TEs that were upregulated at recovery at 2.40-fold over genes that recovered. In contrast, genes that remained repressed sat beside TEs that were downregulated, at 1.92-fold compared to genes that recovered. The cross terms were not enriched and genes that never responded to heat were at baseline in both directions (Fig. 6e and Supplementary Table 15). The TEs need not themselves be persistent, only to be moving in that direction at recovery. Because a transcript initiating in a TE can read through into a neighboring gene on the same strand and therefore produce double counting, we tested the two configurations independently. The enrichment of upregulated TEs nearby persistently upregulated genes was undiminished where read-through cannot happen (2.19-fold, *P* = 0.004), so it does not depend on TE transcripts being counted to the gene. The enrichment of downregulated TEs near persistently downregulated genes was confined to the configuration where read-through can happen (3.0-fold, *P* = 0.0018, against 1.02-fold in every other arrangement, *P* = 0.90; Fig. 6f and Supplementary Table 19), suggesting that local TE silencing spreads into the gene, although this cannot be separated from TE transcripts being counted to the gene. The association is also local rather than a consequence of shared chromosomal position, strengthening as the window narrows to 2.84-fold and 2.75-fold at 2 kb (Extended Data Fig. 10c) and consistent within the pericentromere and on the chromosome arms tested separately (Extended Data Fig. 10d).

Ectopic methylation and persistent misexpression are therefore related but not equivalent. The ectopic DNA methylation records where RdDM acted and grades how strongly individual TEs are downregulated, but it does not by itself specify which genes fail to reset or in which direction, since the same signature accompanies persistent repression at one gene and persistent induction at another. What distinguishes the two gene classes is the TE neighborhood each sits in, by density for the genes that stay repressed and by activity for the genes that stay induced. Taken together, these results suggest that the loss of AGO2 and AGO3 alters the interaction between RdDM and its TE targets, and that the resulting chromatin state changes the expression potential of the genes lying in those neighborhoods without the genes being targeted themselves.

## Discussion

AGO2 and AGO3 act redundantly to protect *Arabidopsis* from prolonged heat stress. Either paralog alone is sufficient, neither single mutant has a survival defect, and overexpression of either AGO2 or AGO3 in *ago23-1* restores survival and shoot apical meristem identity to wild-type levels. Zhang et al. concluded that the two paralogs had diverged functionally because AGO3 failed to complement *ago2-1* in antiviral defense (Zhang et al., 2016), yet for thermotolerance we find them interchangeable. Removing RdDM rescues the defect just as effectively, indicating that the phenotype is caused by RdDM activity in the absence of AGO2 and AGO3 and what the mutant suffers from is an excess of it. Heat suppresses RdDM in wild type, repressing the segment that converts small RNAs into methylation while inducing transcription of *AGO2* and *AGO3* and modestly repressing *AGO4*, so the two paralogs rise as the pathway they restrain is being shut down. The 24-nt siRNA pool itself falls with it, and most clusters lose detectable 24-nt reads in every genotype during heat. We are not aware of this having been reported in *Arabidopsis*, but it matches what has been described in maize, where the 24-nt siRNA pool falls by more than half after 48 hours of heat in tassels and roots, with most of the loss occurring at transposable element loci (He et al., 2019).

In *ago23-1*, AGO4 recovered more 24-nt small RNA than it did from wild type, a shift an order of magnitude larger than the change in the input libraries, and the gain carried the 5′ adenosine signature of Pol IV-derived siRNA. What the mutant changes is therefore not how much small RNA the cell makes but how much of it reaches the chromatin effector, which is what is expected if AGO2 and AGO3 normally hold part of that pool away from AGO4. They are in a position to do so, since AGO4 takes up its guides in the cytoplasm where AGO2 and AGO3 also accumulate (Ye et al., 2012; Jullien et al., 2020), and AGO4 is not selective enough to refuse them, loading guides of any 5′ nucleotide or length, and cleaving its target with similar efficiency in vitro (Wang et al., 2023). Competition of this kind is an established regulatory device in plants, since *Arabidopsis* AGO10 and rice AGO18 act as decoys that outcompete AGO1. AtAGO10 sequesters miR165 and miR166 to protect the HD-ZIP III factors specifying meristem fate and OsAGO18 sequesters miR168 to license antiviral RNAi (Zhu et al., 2011; Wu et al., 2015; Mirlohi et al., 2024). Dynamic regulation of the DICER-like proteins tunes the same balance from the processing side (Liu et al., 2026), and substrate that escapes turnover is rerouted into AGO1 as 22-nt siRNAs that pleiotropically silence the genes it came from (Wu et al., 2020). Each of these operates within one clade or one pathway. AGO2 and AGO3 withhold substrate across both, so effectors of post-transcriptional silencing set how much the chromatin pathway receives, and losing them produces an ectopic chromatin state rather than a change in the level of a few transcripts.

The imbalance is present before any stress, since unstressed *ago23-1* gains 24-nt siRNA and engages RdDM at more loci than wild type. Heat exposes it by requiring that heterochromatin be dismantled and rebuilt, a programmed loss that RdDM is required to constrain and then to reverse during recovery (Pecinka et al., 2010; Hayashi et al., 2020; Sedaghatmehr et al., 2022; Yang et al., 2023). The ectopic methylation that follows is necessary for the persistent misexpression, since removing DRD1 abolishes both, but it does not act gene by gene. The CHH gained during heat is too widely distributed to be selective, lying near roughly a third of all genes whether or not they recover. What tracks the failure is CHG at recovery, which is most elevated at genes that stay repressed compared to those that stay induced, and which among TEs is highest at the elements that are downregulated. CMT3 deposits most CHG methylation on H3K9me2-containing nucleosomes (Jackson et al., 2002; Du et al., 2012) and non-CG methylation shapes H3K9 methylation in turn (Stroud et al., 2014), so a persistent CHG excess reports a heterochromatic state established under heat and never cleared.

TEs in *ago23-1* behave like the genes, unaffected before heat and misregulated in both directions afterwards, unlike *drd1-1*, where they are upregulated at every timepoint. What separates the two classes of gene is the TE neighborhood each sits in. Genes that stay repressed sit in TE-dense neighborhoods beside elements that are downregulated and carry the most CHG methylation at recovery, and genes that stay induced sit beside elements that are upregulated. The association is short range, strengthening as the window narrows to 2 kb, as expected if TEs bring genes under epigenetic control only when inserted within or very near them (Lippman et al., 2004). The same short-range coupling appears under heat in maize, where the TE loci that lose 24-nt siRNA are enriched within 1 kb of genes and those genes show a corresponding shift in expression (He et al., 2019). RdDM reaches genes through these neighbors, since the endogenous targets of DRD1 and Pol V lie beside retrotransposon LTRs and derepressing them raises the expression of nearby loci (Huettel et al., 2006). AGO2 and AGO3 act on the genes through AGO4, which is already known to be required for heterochromatin to recover after heat, since plant-specific histone deacetylases promote its nuclear accumulation and restore heterochromatin, a requirement dispensable in unstressed plants (Yang et al., 2023). An AGO4 receiving more substrate than it should will therefore strengthen the chromatin state it assembles.

What fails in *ago23-1* is not the supply of small RNA nor the capacity to process it, but how that supply is partitioned between the AGO clades, and the state it leaves behind outlasts the stress that produced it. Non-CG methylation and the H3K9me2-marked heterochromatin it reinforces can be maintained long after the transcription that established them has stopped (Bäurle and Trindade, 2020), and somatic memory of this kind is not exclusive to plants. Human induced pluripotent stem cells retain a memory of their somatic cell of origin in repressive chromatin and aberrant non-CG methylation that drives TE overexpression, and reimposing the epigenetic reset of the early embryo clears those domains and corrects both the methylation and the expression defect (Buckberry et al., 2023). Why particular genes should be wired this way is worth speculating about. McClintock proposed that the genome responds to challenge through its transposable elements (McClintock, 1984), and the distribution of TEs around stress-responsive genes together with the regulatory motifs they carry may be central to these networks, since such genes are preferentially flanked by TEs bearing cis-regulatory motifs that recruit stress transcription factors (Deneweth et al., 2022; Quadrana and Henderson, 2025). A full-length copy of the heat-activated retrotransposon ONSEN sits in the first intron of the master regulator of flowering *FLC* in several natural *Arabidopsis* accessions, where it makes the transcript balance of *FLC* responsive to heat through DNA methylation. That allele has increased in frequency in populations under recurrent chemical weeding, which selects for earlier flowering (Raingeval et al., 2024). Evolution therefore samples TE-gene configurations, and selection acts on what it finds, since expression is regulated by the proximal density of silenced TEs and methylated insertions close to genes are preferentially purged (Hollister and Gaut, 2009). The chromatin state we observe may reflect that dependence, since the pathway regulating these elements also sets the expression of the genes beside them, though we cannot test that here. Why these neighborhoods, among the thousands of loci that respond to heat, retain a DRD1-dependent chromatin difference long after the heat has passed remains the question this work raises most sharply.

## Methods

### Plant material and generation of mutants

All lines are in the *Arabidopsis thaliana* Columbia-0 background: *ago2-1* (SALK_003380; Lobbes et al., 2006; Harvey et al., 2011), *ago3-3* (GABI_743B03; Jullien et al., 2020), *drd1-1* (Kanno et al., 2004), *rdr2-1* (SAIL_1277H08; Xie et al., 2004), *ago4-5* (Greenberg et al., 2011), *ago6-2* (SALK_031553; Zheng et al., 2007) and *ago9-2* (SALK_112059; Olmedo-Monfil et al., 2010). Higher-order mutants were generated by crossing and confirmed by PCR genotyping at each locus (Supplementary Table 1).

Three *AGO3* alleles were generated for this study using CRISPR-Cas9 in the *ago2-1* background with a single guide RNA (GAGTCAGTCGGGACTATCGT) targeting *AGO3* exon 1 as described (Rodríguez-Leal et al., 2017). Primary transformants were screened by PCR across the target site followed by *Psh*AI digestion to discriminate wild-type and mutant alleles which lose the *Psh*AI recognition site (Extended Data Fig. 1c). Plants carrying a deletion were self-fertilized and homozygotes were identified in the next generation followed by Sanger sequencing to identify *ago3cr-1* (35 bp deletion, frameshift), *ago3cr-2* (1 bp, frameshift) and *ago3cr-3* (3 bp, in frame). Each allele was recovered in the *ago2-1* background, and for simplicity the resulting double mutant combinations *ago2-1 ago3cr-1*, *ago2-1 ago3cr-2* and *ago2-1 ago3cr-3* are referred to as *ago23-1*, *ago23-2* and *ago23-3*.

*mir403-del*, a deletion of *MIR403* (MI0001072; AT2G47275) which regulates AGO2 and AGO3 through binding sites in their 3’ UTRs, was generated by CRISPR-Cas9 using two guide RNAs flanking the locus (GTTGGCCAGACGCATTCGTG and GAACTCTTACTTATTCAGCC). Rescue constructs were assembled into the Gateway donor vector pDONR221 by Gibson assembly with the NEBuilder HiFi DNA Assembly Cloning Kit (NEB, E5510), using fragments amplified with Phusion High-Fidelity polymerase and primers carrying at least 20 bp of overlap with the adjacent fragment. UB-AGO2 and UB-AGO3 join the *Arabidopsis UBQ10* promoter (AT4G05320) directly to the *AGO2* (AT1G31280) or *AGO3* (AT1G31290) genomic sequence in three fragments. All oligonucleotides are provided in Supplementary Table 1.

### Plant growth conditions and thermotolerance assays

Seeds were surface sterilized and sown on half-strength Murashige and Skoog medium with 0.8% (w/v) agar and 0.1% (w/v) sucrose, 36 seeds per plate. Plates were stratified at 4°C in the dark for 3 days and transferred to a growth chamber at 22°C under long day conditions (16 h light, 8 h dark). For thermotolerance to moderately high temperature (TMHT), seedlings were grown at 22°C for 7 days, transferred to 35°C for 5 days and returned to 22°C for 7 days of recovery. Control plates were held at 22°C throughout and sampled as age-matched unstressed controls. Plates were imaged on an Epson Perfection V550 flatbed scanner. Survival was scored at the end of recovery. Each plate is treated as a biological replicate with the 36 seedlings per plate treated as technical replicates. Genotypes were compared across plates by two-sided Wilcoxon rank-sum test with Benjamini-Hochberg correction. Canopy cover was measured from plate scans as average leaf area per plate using ImageJ.

### Shoot apical meristem dissection and analysis

Shoot apices were dissected at recovery day 3 after TMHT and imaged by differential interference contrast microscopy on a Zeiss AXIO Imager M2 using 20x air and 63x oil (DIC M27) objectives. Tissue sections were counterstained with 20 µg ml^-1^ propidium iodide and imaged with the instrument’s propidium iodide configuration (561 nm excitation). Every dissected plant was scored for the presence of additional meristems, and height and width were measured for each apical meristem and for each additional meristem in Zeiss ZEN (black edition). The height to width ratio was used as the shape statistic, since images were acquired at several magnifications. Where a plant carried an additional meristem, both meristems were imaged at the same magnification. Shape ratios were compared by two-sided Wilcoxon rank-sum test with Benjamini-Hochberg correction, within-plant comparisons by paired Wilcoxon signed-rank test, and the incidence of additional meristems by Fisher’s exact test with Benjamini-Hochberg correction.

To establish when additional meristems arise, Col-0 and *ago23-1* were dissected daily across recovery in a modified assay in which 5-day-old seedlings were exposed to TMHT for 4 days. Younger plants are more easily peeled to expose the meristem, which made daily dissection of a large number of plants practical. Additional meristems were apparent in *ago23-1* by recovery day 2.

### Protein extraction and immunoblotting

Total protein was extracted from inflorescences of Col-0, *mir403-del* and *ago23-1* with the Pierce plant total protein extraction kit (ThermoFisher, A44056) and normalized to 5 mg ml^-1^. Blots were probed with antibodies against AGO2 (1:1000; Agrisera, AS13 2682) and AGO3 (1:1000; GenScript custom antibody raised against unique peptide from AGO3 N-terminus). *mir403-del* was used to enhance the low relative abundance of AGO2 and AGO3 compared to Col-0. The blot is representative of three independent experiments.

### Sample collection and processing

Whole seedlings were collected in pools of 12 at T1C (12-day-old, 22°C), T1 (12-day-old, after 5 days at 35°C), T2C (19-day-old, 22°C) and T2 (19-day-old, T1 plants after 7 days of recovery at 22°C) for Col-0, *ago2-1*, *ago3-3*, *ago23-1*, *drd1-1* and *ago23-1 drd1-1*, frozen in liquid nitrogen and stored at -80°C. Every sequencing library, with read counts and QC status, is listed in Supplementary Table 16. Frozen samples were ground with liquid nitrogen by mortar and pestle prior to nucleic acid extractions. Total RNA was extracted from samples using the Zymo Direct-zol RNA Microprep kit (Cat no. R2061). DNA was extracted with the Zymo Quick-DNA Plant/Seed miniprep kit (Cat no. D6020). All sequencing data were processed with the EPICC/epigeneticbutton Snakemake workflow (https://github.com/cahnlab). Reads were aligned to the TAIR10 reference genome with the TAIR10 gene annotation and TAIR10 transposable element annotation from the same source. Pericentromeric regions were defined as chr1 11.5-18.5 Mb, chr2 1.5-6.0 Mb, chr3 10.5-16.5 Mb, chr4 1.5-6.0 Mb and chr5 8.5-14.5 Mb, and chromosome arms as the remainder.

### mRNA sequencing and analysis

Libraries were prepared with the NEBNext Ultra II directional RNA library prep kit (Cat no. E7760L) and the NEBNext poly(A) mRNA magnetic isolation module (Cat no. E7490L) and sequenced on an Illumina NextSeq 2000 over two runs, paired-end 151 bp on flow cells AAC5ML7HV and AAC5VW5HV and paired-end 101 bp on flow cell 222F3J2NX, with 5 to 6 biological replicates per genotype and timepoint. One library (Col-0, T2, replicate 4) failed, returning essentially no usable reads, and was excluded from downstream analysis. Adapters were trimmed with cutadapt v5.1 (Martin, 2011) and reads were mapped with STAR v2.7.11b (Dobin et al., 2013). Differential expression analysis was performed with edgeR v4.4.0 (Robinson et al., 2010), retaining genes above 1 count per million in at least two libraries, and Gene Ontology analysis with topGO v2.58.0 (Alexa et al., 2006) and rrvgo v1.18.0 (Sayols, 2023). Unless stated otherwise, genes were called differentially expressed at FDR < 0.05 and |log_2_ fold change| ≥ 2. Expression is reported as normalized counts per million.

Two classes of persistently misexpressed gene were defined by the same criteria applied in opposite directions. Stuck-off genes are those significantly downregulated in *ago23-1* relative to Col-0 at T2 and stuck-on genes those significantly upregulated, both at the differential expression thresholds above. From each class were removed genes that changed in the same direction in *drd1-1* alone at T2, so that membership requires the loss of AGO2 and AGO3 rather than the loss of DRD1, and genes already differentially expressed relative to Col-0 at either unstressed control, T1C or T2C, so that the class is heat dependent. Rescue in *ago23-1 drd1-1* was recorded for each gene but never used as a criterion, which leaves the degree of DRD1 dependence a measured property of each class rather than a condition of belonging to it. This gave 561 stuck-off and 438 stuck-on genes.

For analyses of methylation by expression behavior, genes were partitioned on their response to heat in *ago23-1* as recovered (differentially expressed at T1 but not at T2), non-heat-responsive (never differentially expressed at either timepoint), or persistently misexpressed (differentially expressed in the same direction at both).

Similarity between genotypes was assessed by two one-sided *t*-tests on per-gene log_2_ fold changes with a margin of ±0.5 log_2_ and α = 0.05, shown as the 90% confidence interval.

### Small RNA sequencing and analysis

Libraries were prepared from 1000 ng of total RNA with the NEXTflex Small RNA-seq kit v4 and sequenced on an Illumina NextSeq 2000 (single-end, 51 bp), with 3 to 4 biological replicates per genotype and timepoint. Adapters were trimmed with cutadapt v5.1 (Martin, 2011) and reads were depleted of structural RNAs by mapping to rRNAs, snoRNAs and tRNAs with bowtie2 v2.5.4 (Langmead and Salzberg, 2012). The remaining reads were mapped to the nuclear genome (chr 1-5) and clustered with ShortStack v4.1.2 (Shahid and Axtell, 2014; Johnson et al., 2016), using the miRBase *A. thaliana* annotation as known miRNAs (https://www.mirbase.org/download/ath.gff3).

Clusters were called jointly across all libraries. The DicerCall annotation from each library was mapped onto the consensus clusters and an siRNA cluster was retained if it was not annotated as a MIRNA locus and at least two libraries called it 21 to 24 nt. The dominant size class of a cluster is the most frequent size class among its calls. Cluster counts were normalized with DESeq2 v1.46.0 (Love et al., 2014) and contrasts were taken within timepoint, with shrunken fold changes estimated by apeglm (Zhu et al., 2019).

Clusters were classified by their dependence on DRD1 by *k*-means clustering (*k* = 4) of the log_2_ fold change against Col-0 at the unstressed control, across the five mutant genotypes. Clustering was performed independently at each timepoint. A cluster was labelled DRD1-dependent or DRD1-independent if it behaved at that timepoint as the corresponding group had at the unstressed control, so that the same label follows a cluster across the time course even when group membership shifts.

For 5′ nucleotide composition, clusters were filtered to MIRNA loci or to loci with a DicerCall of 21 to 24 nt. The 5′ nucleotide of the major RNA at each cluster was tabulated, and composition is reported as the percentage of clusters with a 5′ adenosine. Comparisons between genotypes used two-sided Wilcoxon rank-sum tests with Benjamini-Hochberg correction, and proportions were compared with Fisher’s exact test.

### AGO immunoprecipitation

Immunoprecipitations were performed on whole seedlings collected at T1C from Col-0 and *ago23-1*, using 1 g of tissue per sample. Tissue was ground in liquid nitrogen and lysed in 1 ml of IP buffer (50 mM Tris-HCl pH 7.6, 150 mM NaCl, 10% (v/v) glycerol, 0.1% (v/v) IGEPAL CA-630) supplemented with HALT protease inhibitor cocktail (ThermoFisher, 78430) for 30 min at 4°C with rotation, and cleared at 21,000 g for 15 min at 4°C. An aliquot of the cleared lysate was retained as the input fraction. The remainder was split into four equal volumes, one antibody was added to each, and the fractions were incubated for 2 h at 4°C with rotation, followed by 10 µl of Dynabeads Protein A (ThermoFisher, 10001D) equilibrated in the same buffer for a further 2 h at 4°C. Beads were washed three times for 5 min in 1 ml of IP buffer without protease inhibitor and once in 1 ml of PBS. Native antibodies against AGO1 (Agrisera, AS09 527), AGO2 (Agrisera, AS13 2682) and AGO4 (Agrisera, AS09 617) were used, with rabbit IgG (Agrisera,

AS10 916) as a non-specific control, adding 5 µg of antibody per immunoprecipitation. Four biological replicates were prepared for each genotype.

Beads and input aliquots were resuspended in 1 ml of TRIzol, RNA was extracted with the Zymo Direct-zol RNA Microprep kit (Cat no. R2061), and small RNA libraries were prepared and sequenced as for the total small RNA libraries.

Immunoprecipitated and input libraries were adapter trimmed and depleted of structural RNAs as described for the total small RNA libraries, and size distribution and 5′ nucleotide composition were computed from the filtered reads. Three measures were taken per library over reads of 18 to 30 nt. The 24-nt share is the percentage of those reads that are 24 nt. The canonical share is the percentage falling between 21 and 24 nt, the range of known DCL products. The window contrast is the mean percentage of reads with a 5′ adenosine across 21 to 24 nt minus the mean across the remaining sizes. All three were taken within each library and reported both unweighted and weighted by read count. Genotypes were compared by two-sided Welch’s *t*-test. No synthetic spike-ins were added, so all quantities are compositional and absolute loading was not measured. Per-library size and 5’ nucleotide composition are provided in Supplementary Table 17.

### DNA methylation sequencing and analysis

DNA sequencing libraries were prepared with the Oxford Nanopore native barcoding kit SQK-NBD114-24, with two biological replicates per genotype and timepoint. Sequencing used a PromethION with R10.4.1 flow cells. Basecalling, 5mC and 5hmC calling and alignment to TAIR10 were performed with dorado v0.9.1 (https://github.com/nanoporetech/dorado) (model dna_r10.4.1_e8.2_400bps_sup@v5.0.0, modification model 5mC_5hmC@v3) and alignments were sorted with samtools v1.21 (Danecek et al., 2021). Per-cytosine pileups were generated for each replicate with modkit v0.6.1 (https://github.com/nanoporetech/modkit), retaining calls above a modification probability of 0.75. Replicates were pooled by summing modified and unmodified read counts at each cytosine, and pooled counts were converted to CX report format and to coverage tracks. Differentially methylated regions were called with DMRcaller v1.38.0 (Catoni et al., 2018) in 200 bp bins, requiring *P* < 0.01, at least 5 cytosines per region, 3 reads per cytosine, a minimum size of 50 bp, a minimum gap of 200 bp, and a minimum proportion difference of 0.3 for CG, 0.2 for CHG and 0.1 for CHH. CHG and CHH site densities at the T1 CHH hyper-DMR windows, which set whether a CHG region can be called at all, are provided in Supplementary Table 18.

Methylation was also scanned in fixed windows. Each protein-coding gene body plus 10 kb on either side was tiled into 200 bp windows and mean methylation was extracted from the pooled tracks. A window was called a CHH-gain window if, during heat, *ago23-1* reached at least 5% CHH, exceeded Col-0 by at least 3 percentage points and remained at or below 2% in *ago23-1 drd1-1*. Windows with fewer than 3 covered cytosines, or without a value in either genotype, were excluded. A gene carries a CHH-gain hotspot if at least one window lies within its gene body or the 10 kb flanking it on either side.

TE methylation was measured over the TAIR10 transposable element annotation and gene body methylation over TAIR10 protein-coding genes. Metaplots were generated with deepTools v3.5.6 (Ramírez et al., 2016) over 90 bins of 100 bp, comprising 2 kb upstream, the scaled TE body, and 2 kb downstream. Analyses comparing CHH with CHG used only TEs with a methylation value in both contexts. Heat-induced CHH change specific to *ago23-1* was calculated per TE as the change from T1C to T1 in *ago23-1* minus the same change in Col-0. Paired per-element differences between genotypes were tested by two-sided Wilcoxon signed-rank test and differences between element classes by Wilcoxon rank-sum test. TEs ranked on this value were divided into deciles; decile medians are shown with 95% percentile bootstrap intervals from 2,000 resamples and the trend across deciles assessed by Spearman’s *rho*.

On chromosome-arm siRNA clusters, the change in siRNA abundance in *ago23-1* relative to Col-0 was compared between DRD1-dependent and DRD1-independent clusters by two-sided Wilcoxon rank-sum test, and the proportion of clusters overlapping at least one CHH-gain window was compared between the same two groups by Fisher’s exact test and reported as fold enrichment. Within DRD1-dependent clusters, the proportion with CHH gain was compared across deciles of *ago23-1* siRNA abundance and modelled as a risk ratio per unit log_2_ fold change.

TE superfamily enrichment among CHH-gain windows was assessed by Fisher’s exact test with Benjamini-Hochberg correction against the TEs within the scanned region, over the 16 annotated superfamilies present there and excluding the uninformative labels Unassigned and LINE? before testing, and displayed as log_2_ fold enrichment with 95% Wilson intervals. All other analyses use the complete TE annotation.

Coupling between cytosine contexts was measured over each gene body plus 10 kb in genes with at least one CHH-gain window, comparing CHG at the windows that gained CHH during heat with CHG at the windows that did not. Windows meeting the CHH-gain criteria were found at 503 of the 561 stuck-off genes. Differences between gene classes are reported as the 95th percentile of the per-window difference within each gene, referenced to the recovered class, with bootstrap confidence intervals from 2,000 resamples.

### TE expression

TE loci were taken from the TAIR10 transposable element annotation. Each element was annotated for genic context as exonic, intronic, proximal or intergenic, with its orientation and distance relative to the nearest gene; elements on the same strand within 2 kb downstream of a gene 3′ end were flagged as compatible with read-through, retained throughout and reported separately where indicated.

Reads from the mRNA libraries of all six genotypes at all four timepoints were counted over TE loci and over TAIR10 genes with featureCounts v2.0.6 (Liao et al., 2014), once from uniquely mapping reads and once with multimapping reads distributed fractionally by their number of alignments; the fractional table is used throughout and the unique table is reported as a conservative alternative. TEs and genes were modelled together in a single count matrix with DESeq2 v1.46.0 (Love et al., 2014) under one combined factor of genotype and timepoint, each comparison taken as an explicit contrast, with size factors estimated from gene rows only using controlGenes. P values were adjusted by Benjamini-Hochberg across all features in each contrast, genes and TEs together, and are therefore reported as adjusted *P* rather than as a TE-level false discovery rate.

### Association between TE behavior and persistent gene classes

TEs lying within 2, 5 or 10 kb of a gene body were paired with the persistent gene classes and with the recovered class, over the 2,783 TEs that received an adjusted *P* value in the *ago23-1* against Col-0 contrast at T2. For each gene, a signed concordance index was computed as the number of upregulated minus the number of downregulated TEs divided by the number tested, and genes with no tested TE in the window were excluded and counted separately. Classes were compared by two-sided Wilcoxon rank-sum test and proportions by Fisher’s exact test, reported as fold enrichment with 95% Wilson intervals and referenced to the recovered class.

Pairs were further partitioned by whether the TE lies upstream or downstream of the gene and whether it shares the gene’s strand, which isolates the configurations in which a transcript initiating in the TE cannot be counted to the gene. Associations were also computed within each genic context stratum, separately for TEs overlapping the gene, and separately for the pericentromere and the chromosome arms. TE superfamily composition among differentially expressed elements was assessed by Fisher’s exact test with Benjamini-Hochberg correction against the tested universe.

### Statistics and reproducibility

Statistical tests are named in each figure legend. Differences between percentages are given in percentage points. No statistical method was used to predetermine sample size. Meristems were measured by an observer blinded to genotype and survival rate was measured by an observer blinded to genotype. One sequencing library was excluded, as described above.

## Data availability

The mRNA-seq, small RNA-seq, AGO immunoprecipitation small RNA-seq and nanopore DNA methylation data generated in this study will be publicly available upon publication. Source data for the figure panels are provided in Supplementary Table 20, one sheet per panel, named for the panel it supports. Panels whose values are already given in another supplementary table or dataset are not repeated there, and the genome-wide per-feature panels are derived from the deposited sequencing data.

## Code availability

Primary data processing used the EPICC/epigeneticbutton Snakemake workflow (https://github.com/cahnlab). Custom code for the analyses and figures will be deposited in a public repository and archived with a DOI upon publication. Analyses used R v4.4.2 with data.table v1.18.2.1, GenomicRanges v1.58.0 (Lawrence et al., 2013) and rtracklayer v1.66.0 (Lawrence et al., 2009).

## Author contributions

J.L. and R.A.M. designed the study. J.L., V.V., D.Z. and H.L. performed experiments. J.L. and E.E. analyzed and/or interpreted the data. J.C., S.B., L.G.S., J.S., U.R. and J.-S.P. assisted with experiments or generated resources. J.L. and R.A.M. wrote the manuscript. J.L. and R.A.M. acquired funding.

## Acknowledgements

We thank the Cold Spring Harbor Laboratory Sequencing Shared Resource and Plant Growth Facility for their support of this work. J.L. was supported by a National Science Foundation Postdoctoral Research Fellowship in Biology (award no. 2109794). R.A.M. is an Investigator of the Howard Hughes Medical Institute. Any opinions, findings, and conclusions or recommendations expressed in this material are those of the authors and do not necessarily reflect the views of the National Science Foundation.

---

**Extended Data Figure 1.**
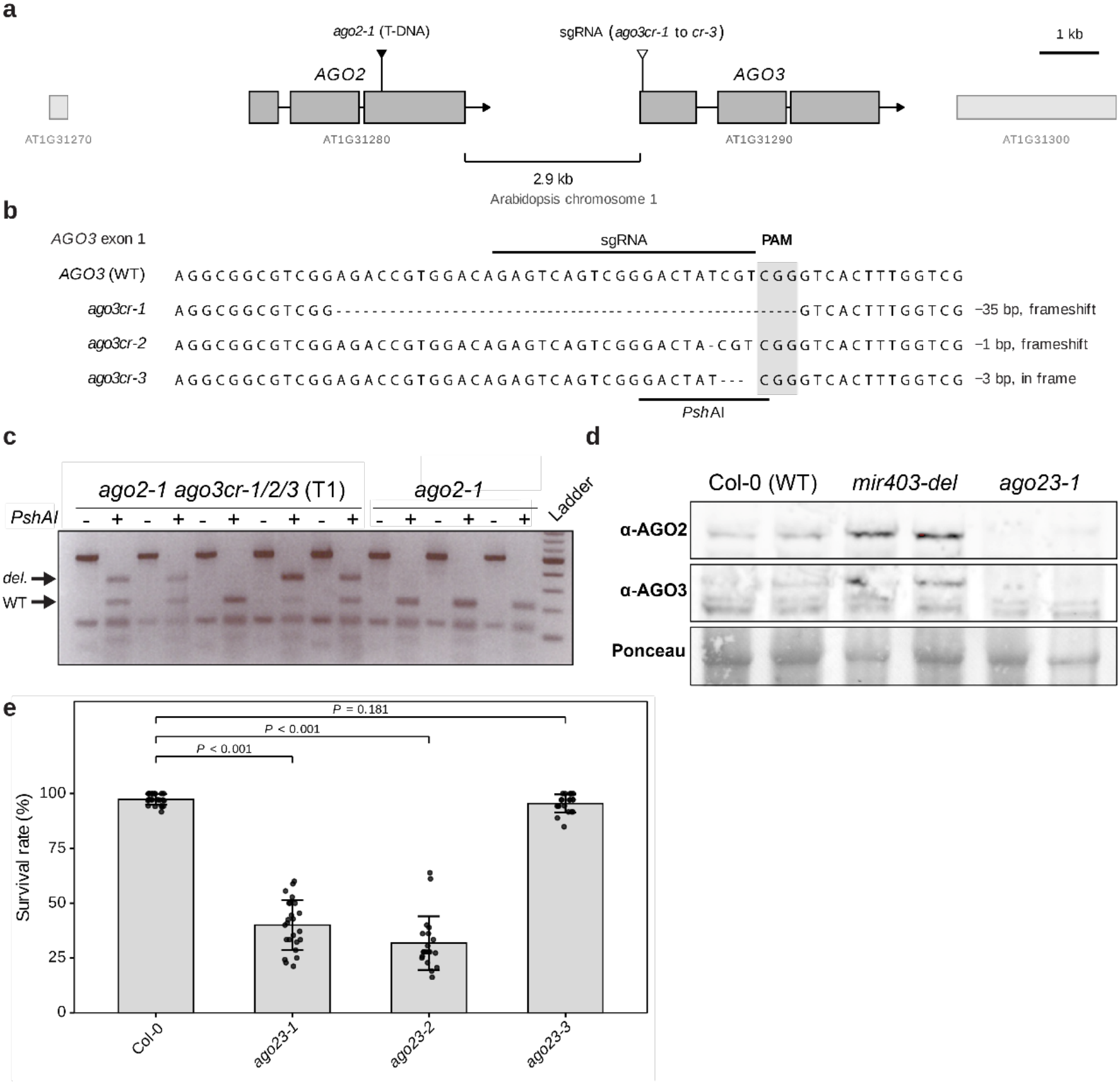
Generation and evaluation of *ago2-1 ago3cr* alleles. **a**, *AGO2* (AT1G31280) and *AGO3* (AT1G31290) are tandemly duplicated on chromosome 1, transcribed in the same orientation and separated by 2,949 bp. The filled triangle marks the *ago2-1* T-DNA insertion (SALK_003380), the hollow triangle marks the sgRNA target in *AGO3* exon 1. **b**, Sequence alignment of three independent CRISPR alleles of *AGO3* to Col-0 sequence. Dashes mark deleted bases: *ago3cr-1*, 35 bp deletion (frameshift), *ago3cr-2*, 1 bp deletion (frameshift), *ago3cr-3*, 3 bp deletion (in frame). The sgRNA protospacer and PAM are marked above; the *Psh*AI recognition site is marked below. **c**, Genotyping strategy by *Psh*AI digest of a single PCR product across the target site, in representative T1 plants. Uncut product (del.) indicates a deletion allele; the cut product (WT) indicates an intact site. **d**, Western blot against AGO2 and AGO3 from inflorescences in Col-0, *mir403-del* and *ago23-1*. AGO2 or AGO3 is undetectable in *ago23-1*. **e**, Average survival after TMHT for Col-0 (97.4%; *n* = 24), *ago23-1* (40.0%; *n* = 24), *ago23-2* (31.8%; *n* = 20) and *ago23-3* (95.5%; *n* = 20). Each point is one plate; bars show mean ± s.d. Brackets give Wilcoxon p values against Col-0, BH-corrected across the three comparisons. Both frameshift alleles are severely thermosensitive, while the in-frame allele is not detectably different from wild type (*P* = 0.181).

**Extended Data Figure 2.**
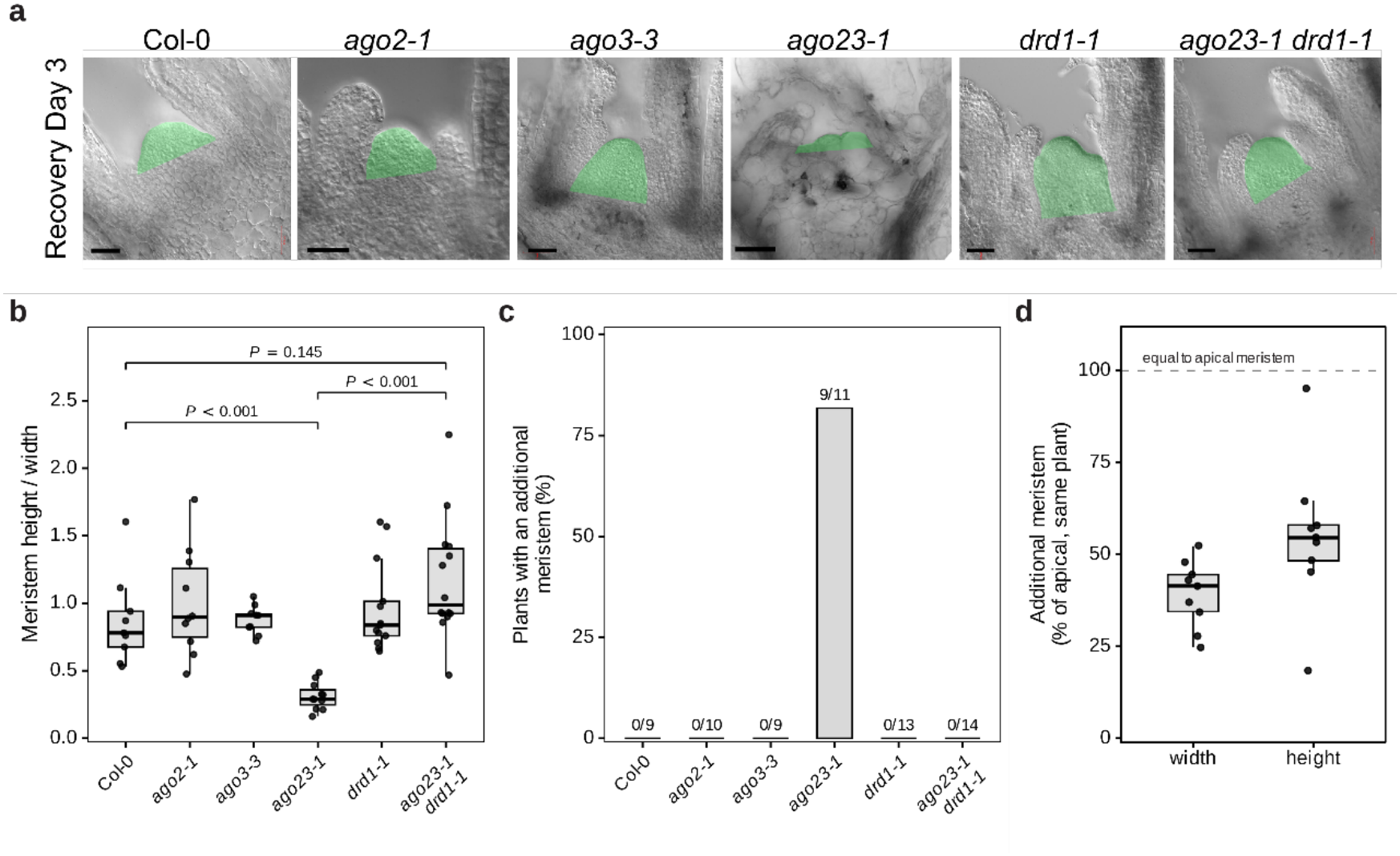
Heat-stressed *ago23-1* plants gain additional meristems with deformed morphology during recovery. **a**, Examples of dissected shoot apices of all six genotypes at recovery day 3 with meristems highlighted. (scale bar = 500 µm) **b**, Meristem height/width ratio. Medians: Col-0 (0.781; *n* = 9 plants), *ago2-1* (0.896; *n* = 10), *ago3-3* (0.910; *n* = 9), *ago23-1* (0.290; *n* = 11), *drd1-1* (0.838; *n* = 13), *ago23-1 drd1-1* (0.986; *n* = 14). Boxes are median and interquartile range; points are individual plants. Wilcoxon p-value with BH correction. **c**, Proportion of plants carrying at least one additional meristem: 9 of 11 (*ago23-1*), 0 of 9 (Col-0), 0 of 10 (*ago2-1*), 0 of 9 (*ago3-3*), 0 of 13 (*drd1-1*), 0 of 14 (*ago23-1 drd1-1*). Fisher’s exact test versus *ago23-1*, BH-corrected: *P* = 3.3 × 10^−4^ against Col-0 and *P* = 5.4 × 10^−5^ against the triple. **d**, Size of the additional meristem relative to the apical meristem on the same plant, *n* = 9 paired plants. The dashed line marks equality.

**Extended Data Figure 3.**
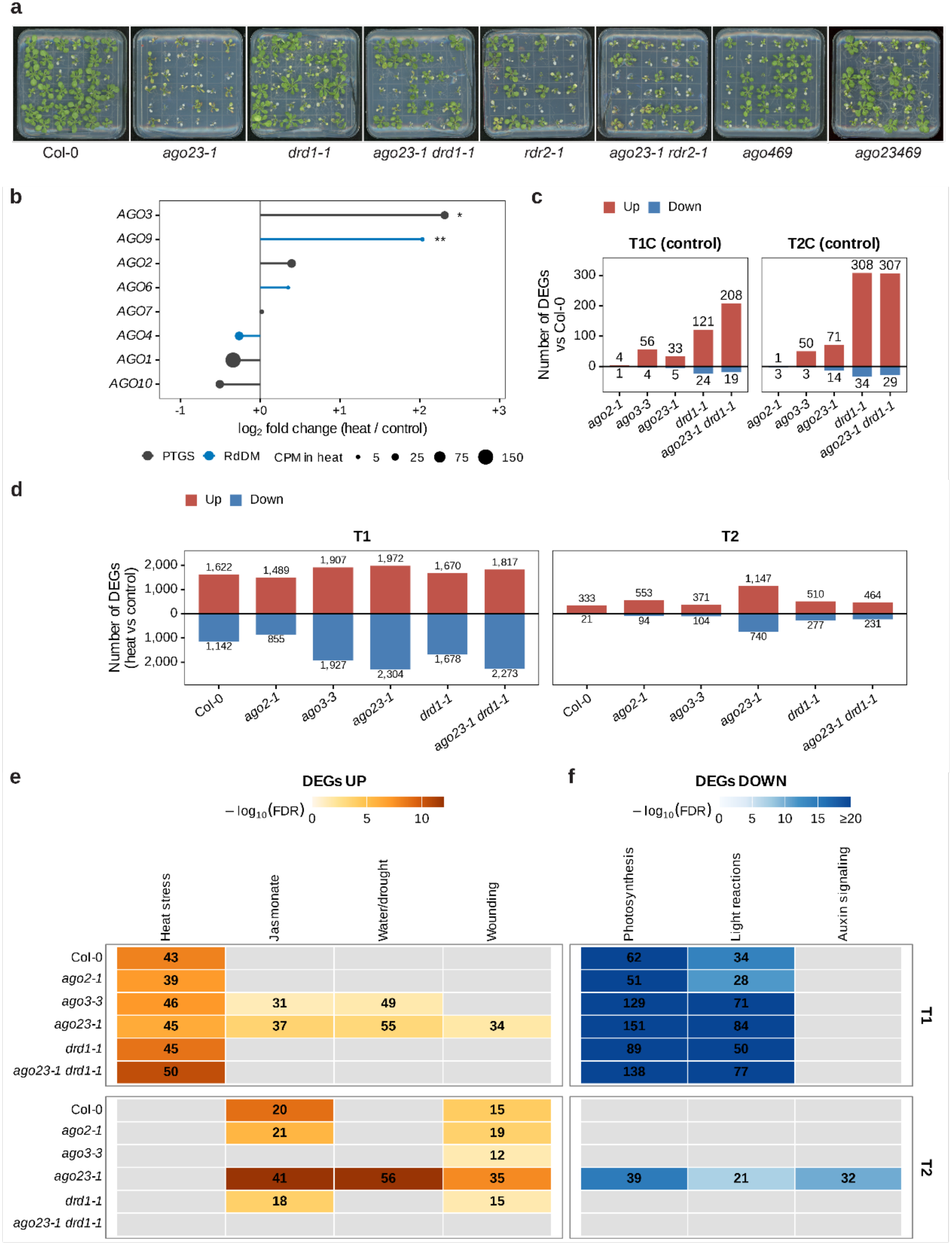
Additional support of RdDM epistasis in thermotolerance of *ago23-1*. **a**, TMHT plate photographs for the RdDM epistasis series, 36 seedlings per plate. **b**, ARGONAUTE family expression in Col-0, unstressed versus heat. *AGO3* is strongly induced, *AGO2* modestly induced and *AGO4* reduced. *AGO9* and *AGO6* also rise but from near-zero T1C expression (0.6 and 2.3 CPM), which inflates their ratios; point size encodes T1 CPM. **c**, DEGs relative to Col-0 in the two unstressed control timepoints. **d**, Within-genotype DEG comparison showing T1 vs T1C and T2 vs T2C. Every genotype mounts a response of comparable magnitude while *ago23-1* shows a slightly stronger T1 response and divergent response at T2. **e**,**f**, Functional enrichment of within-genotype DEG sets, upregulated (**e**) and downregulated (**f**). GO term names have been modified to fit.

**Extended Data Figure 4.**
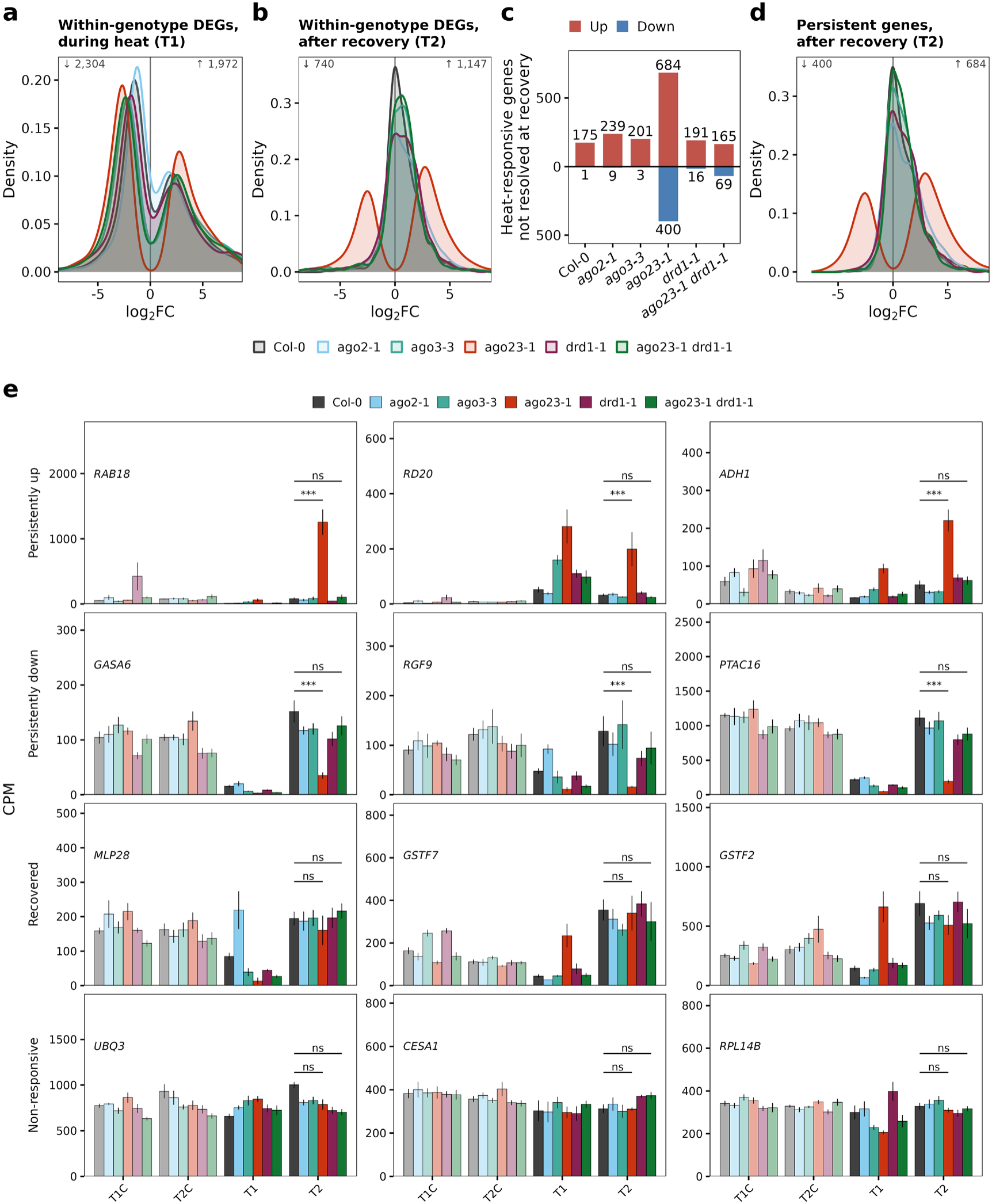
Ectopic gene expression and persistent mis-regulation in *ago23-1* vs other genotypes is DRD1-dependent. **a**, Distribution of within-genotype log_2_ fold changes for *ago23-1* DEGs during heat (T1), and **b**, the same at recovery (T2), across all genotypes. **c**, Heat-responsive genes that fail to resolve at recovery: 684 up and 400 down in *ago23-1*, against 1 (Col-0), 9 (*ago2-1*), 3 (*ago3-3*), 16 (*drd1-1*) and 69 (*ago23-1 drd1-1*). **d**, The persistently mis-expressed *ago23-1* gene set (*n* = 1,076 genes) measured at recovery across all genotypes. **e**, Examples of the four gene expression behaviors, three genes per class, shown across all six genotypes at all four timepoints. Classes are defined on the between-genotype contrast against Col-0, matching Figure 2c. Persistently up or down genes are differentially expressed at both T1 and T2, recovered genes at T1 but not at T2, and non-responsive genes at neither. Genes were selected in two stages. A qualifying pool was defined by rule within each class, giving 99 persistently up, 144 persistently down, 631 recovered and 20,972 non-responsive genes after a floor of 20 CPM in Col-0, and three genes were then chosen from each pool for biological relevance rather than by rank, so the examples are representative of their pool rather than its extremes. Bars are mean CPM with s.e.m. across biological replicates. Brackets give the Benjamini-Hochberg adjusted *P* from the modelled between-genotype contrasts at recovery. The Col-0 versus *ago23-1* bracket is definitional for every class and is shown for completeness rather than as a test. The informative comparison is Col-0 versus *ago23-1 drd1-1*, which is not significant for any of the twelve genes.

**Extended Data Figure 5.**
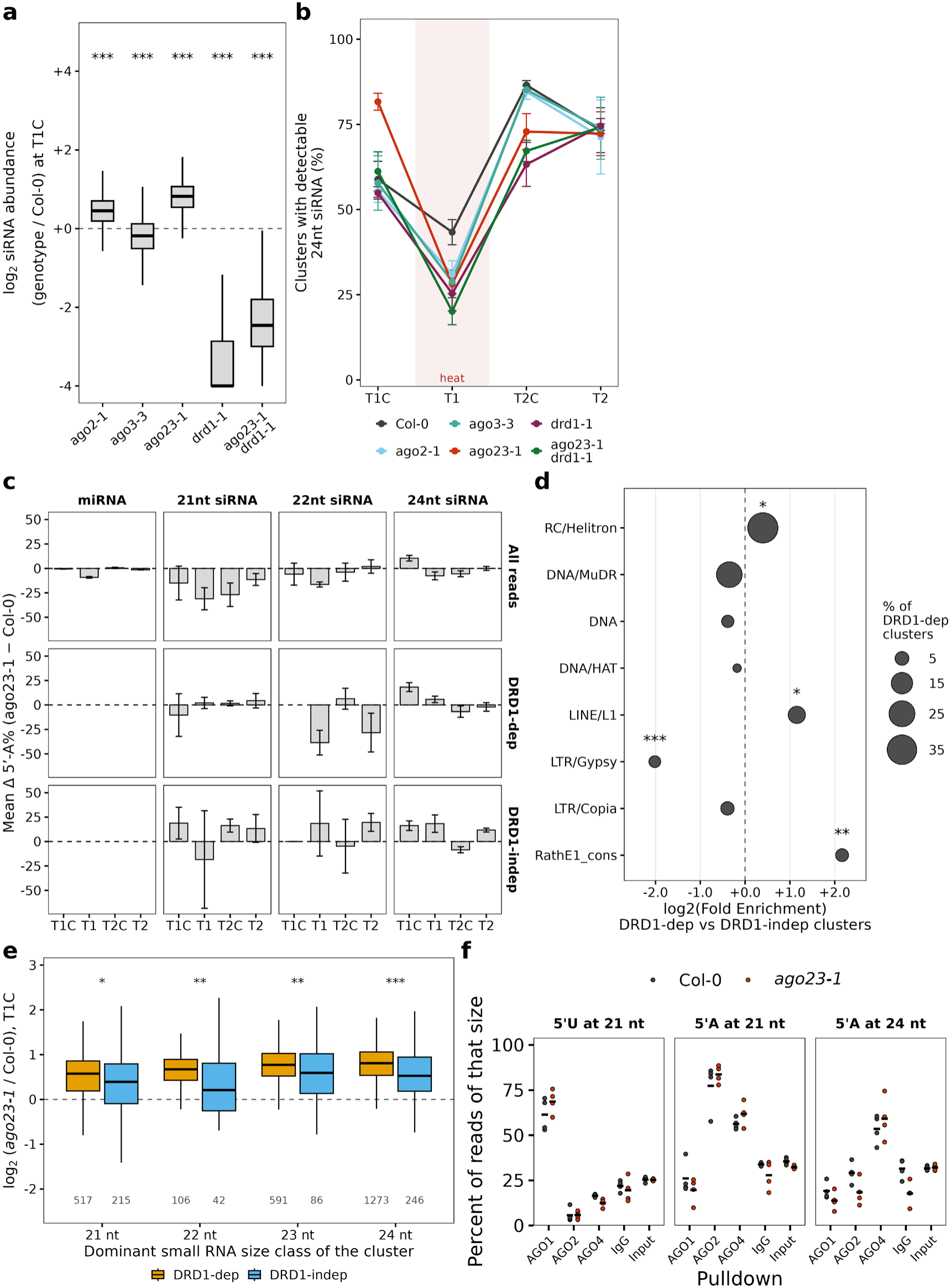
Additional support for ectopic siRNA gain in *ago23-1*. **a**, Log2 siRNA abundance relative to Col-0 at the unstressed control (T1C), by genotype, across DRD1-dependent clusters. **b**, Fraction of clusters with detectable 24-nt reads, per genotype and timepoint. *ago23-1* reaches 81.6% before heat against 54.9-61.2% elsewhere (*P* = 9.7 × 10^−5^). **c**, 5′-adenosine enrichment in *ago23-1* relative to Col-0, by size class and timepoint. **d**, TE superfamily fold enrichment in DRD1-dependent clusters against DRD1-independent clusters. **e**, *ago23-1* siRNA excess at T1C by the dominant size class of the cluster, DRD1-dependent versus independent (p values against Col-0, BH-adjusted). **f**, 5′ nucleotide composition of each pulldown, given as the percentage of reads of a stated length that begin with the stated base, in four biological replicates per genotype. Each antibody recovers the expected AGO substrate, with AGO1 reaching 65.1% 5′U at 21 nt, AGO2 80.6% 5′A at 21 nt and AGO4 56.3% 5′A at 24 nt against 20.7%, 30.8% and 24.6% in the IgG mock. The AGO1 and AGO4 pulldowns are therefore specific. The AGO2 signature is undiminished in *ago23-1* (77.5% to 83.7%), although AGO2 protein is undetectable in that genotype by western blot, so the AGO2 antibody is not IP-specific and the AGO2 libraries are not interpreted anywhere in this work. Horizontal rules are per-genotype means and points are individual libraries.

**Extended Data Figure 6.**
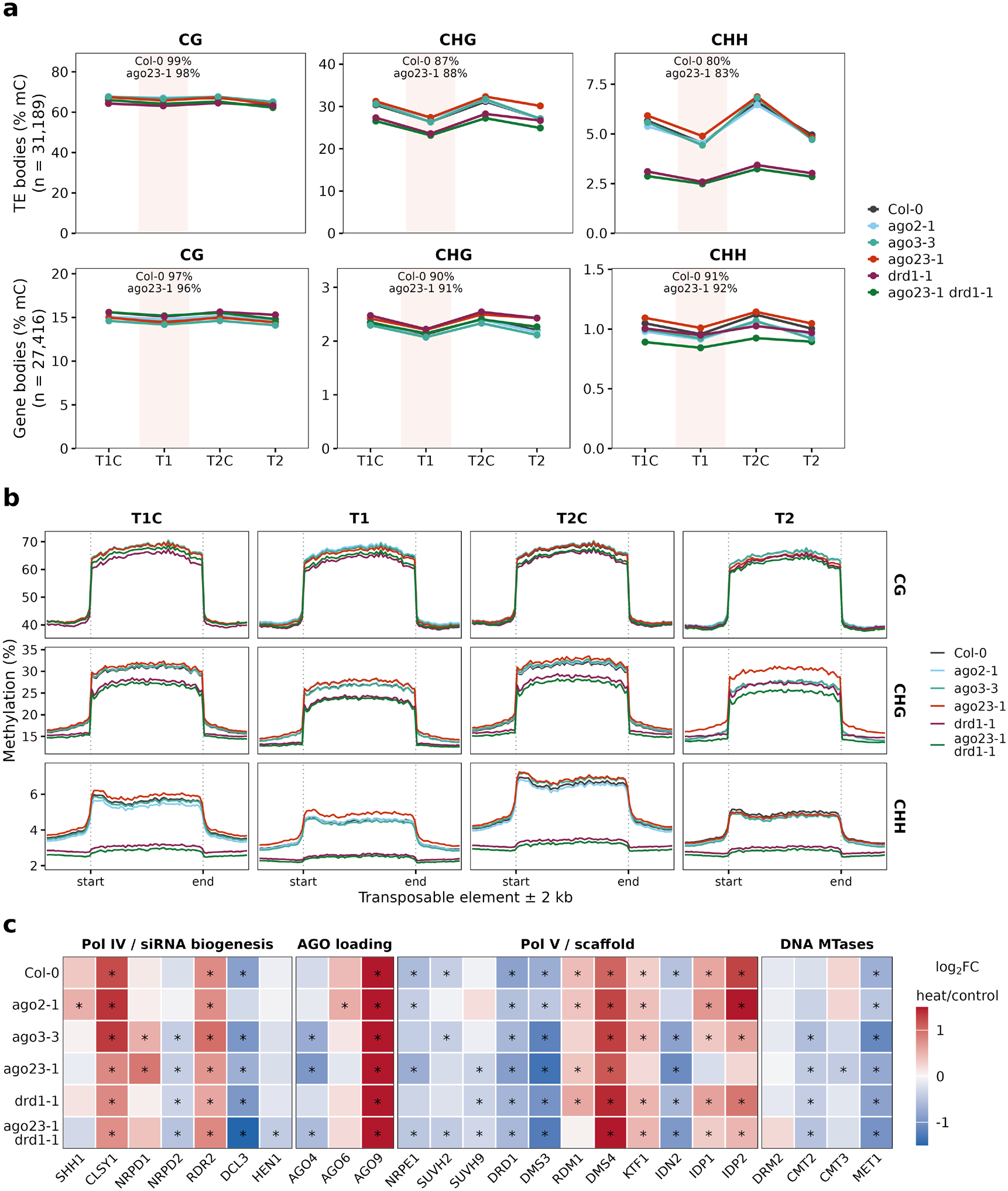
Additional support for ectopic gain of non-CG methylation in *ago23-1*. **a**, Methylation levels in all contexts across time course for TEs (top, *n* = 31,189) and protein-coding genes (bottom, *n* = 27,416; TAIR10 protein-coding genes). Col-0 and *ago23-1* percentages indicate the amount retained at T1 versus unstressed control (T1C). **b**, TE methylation metaplots in all contexts across all time points and genotypes. **c**, Transcriptional response of the canonical RdDM pathway genes to heat showing within genotype comparisons of log2 fold change of heat (T1)/control (T1C). Asterisks denote FDR < 0.05.

**Extended Data Figure 7.**
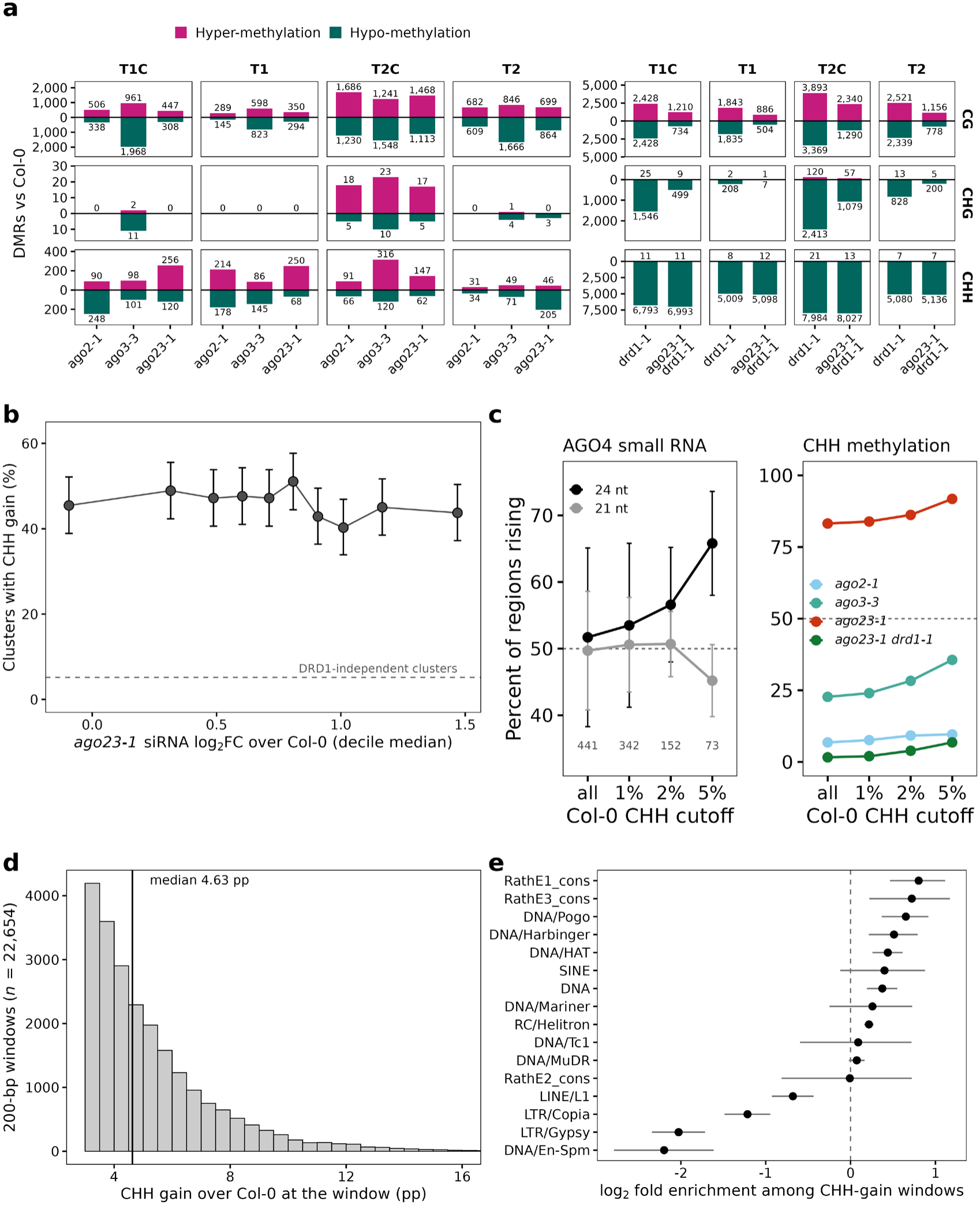
Additional support for DNA methylation changes in *ago23-1* and heat-dependent CHH gain loci. **a**, The complete DMR landscape relative to Col-0 in all three contexts across the time course. **b**, siRNA expression changes in *ago23-1* versus Col-0 in deciles plotted against percentage of clusters with CHH gain, indicating that siRNA dosage does not affect CHH gain: 0.96-fold between the top and bottom siRNA deciles, risk ratio 0.969 per unit log_2_ fold change (*P* = 0.48). **c**, AGO4-associated small RNA in *ago23-1* and CHH methylation measured on identical 250 kb regions, restricted progressively to regions of higher Col-0 CHH. AGO4’s 24-nt share rises from 51.7 to 65.8% of regions while 21 nt stays at the 50% null; on the same regions CHH rises in *ago23-1* at 83.2 to 91.8% of them, far less in either single mutant, and essentially not at all once DRD1 is also removed (1.6 to 6.8%). The two axes differ and are not comparable; the 50% line is the shared anchor, not the scale. siRNA error bars are a perturbation s.d. **d**, Amplitude of the CHH gain across all CHH gain windows (median +4.63%). Left-censored at the 3 percentage point criterion that defines a window. **e**, TE superfamily composition of the CHH-gain windows: 76% of the 22,654 windows overlap a TE. Fold enrichment is calculated against all TEs (background) versus TEs containing CHH gain windows within 5kb of protein coding genes. RC/Helitron 1.12 (*P* = 3.6 × 10^−15^), RathE1_cons 1.58, LTR/Gypsy 0.29 (*P* = 9.5 × 10^−45^; Fisher’s with BH correction). Points show 95% Wilson interval on the hit proportion scaled by the genome-wide rate, so an interval crossing zero marks a non-enriched family.

**Extended Data Figure 8.**
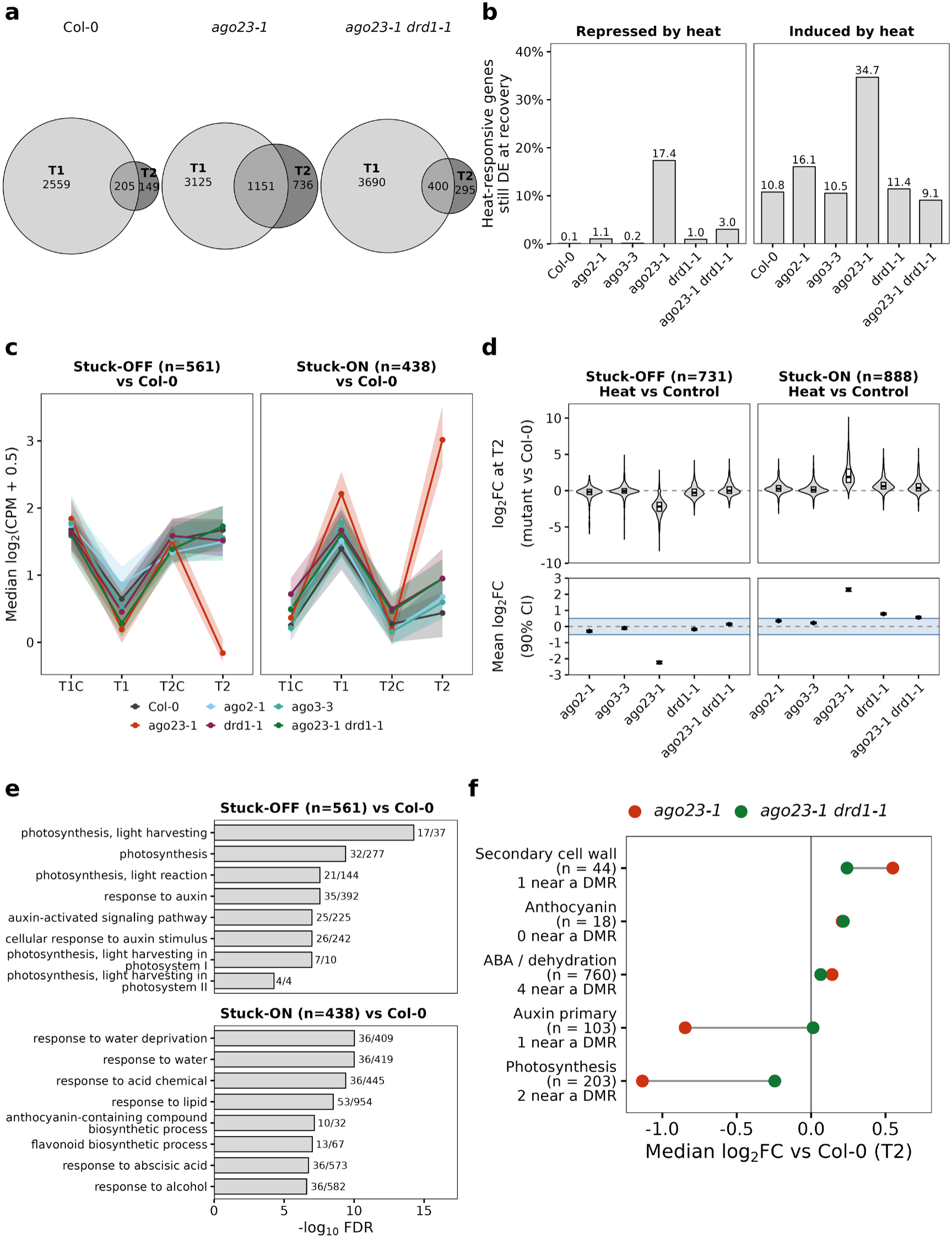
The persistent gene classes, their genetics and the programs they constitute. **a**, Intersections of within-genotype heat-induced (T1 vs T1C) and recovery (T2 vs T2C) differentially expressed genes, showing that *ago23-1* retains a large proportion of its T1 response into T2. **b**, The same comparison as a percentage of each genotype’s own heat response, for all six genotypes, split by direction. **c**, Expression trajectories of both persistent classes across all six genotypes (companion to Figure 5a). **d**, Replication of the rescue result with persistence defined within each genotype (heat versus its own control, *n* = 731 stuck-off and 888 stuck-on). **e**, GO:BP enrichment, stuck-off versus stuck-on. The two classes share no enriched term. **f**, Module arithmetic for all five coordinated modules: median log_2_ fold change in *ago23-1* and *ago23-1 drd1-1*, with each module’s size and the number of its genes lying within 10 kb of a hypermethylated DMR.

**Extended Data Figure 9.**
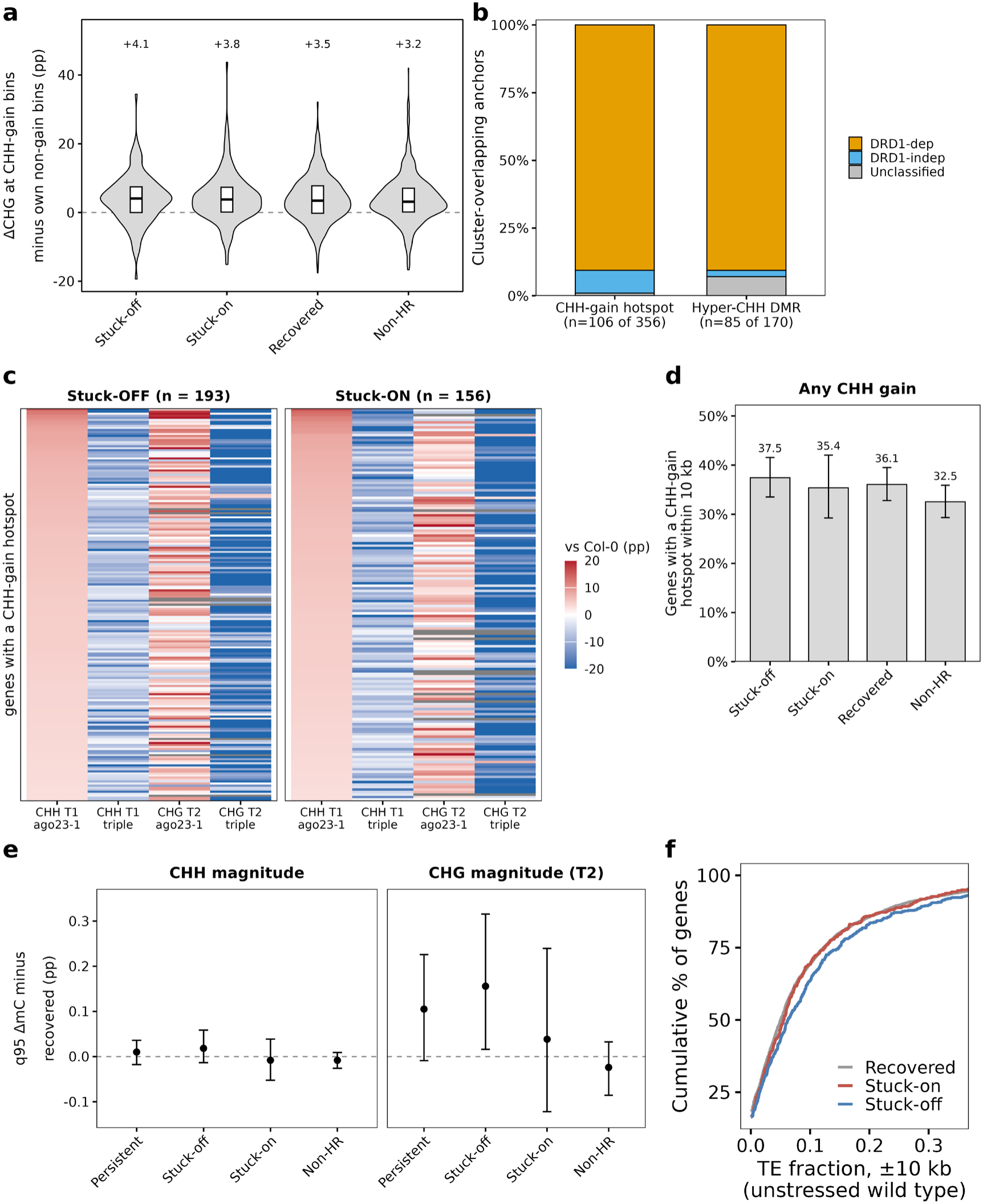
Associations between ectopic DNA methylation and the persistent gene classes. **a**, CHG methylation at a gene’s own CHH-gain positions exceeds CHG at its own non-gain positions by +3.378 percentage points (*n* = 2,089 genes, *P* = 3.15 × 10^−133^). Per class the coupling is 4.1, 3.8, 3.5 and 3.2 percentage points and does not differ between classes (Kruskal-Wallis *P* = 0.91). The comparison is made within gene, which removes between-gene variation. **b**, siRNA cluster class at *ago23-1* T1 CHH-gain hotspots near stuck-OFF gene transcription start sites, and at the CHH hyper-DMRs nearest stuck-OFF genes. Of the anchors overlapping a called cluster (*n* = 106 of 356 and 85 of 170), 91% of each set overlaps a DRD1-dependent cluster. **c**, Expression and methylation at every gene of each class carrying a CHH-gain hotspot, 193 stuck-off and 156 stuck-on. The two classes carry hotspots at indistinguishable rates (34.4% and 35.6%) and behave alike at them, with CHG at recovery exceeding Col-0 at 81.6% and 75.9% and expression returning to Col-0 levels in *ago23-1 drd1-1* at 98.4% and 99.4%. Values are clipped at ±20 percentage points. **d**, Percentage of each class with an ectopic CHH-gain window within 10 kb, from the symmetric scan: 37.5%, 35.4%, 36.1% and 32.5% (heat-responsive against non-responsive, *P* = 0.065). **e**, Upper-tail methylation difference at recovery by class, referenced to recovered genes. (Left) CHG is elevated at stuck-off genes (+0.156, *P* = 0.005) and flat at stuck-on genes (+0.038, *P* = 0.83) and at genes that never responded to heat (−0.024, *P* = 0.35). (Right) The equivalent CHH comparison separates no class from any other. **f**, Cumulative distribution of TE content in the 10 kb flanks of each class.

**Extended Data Figure 10.**
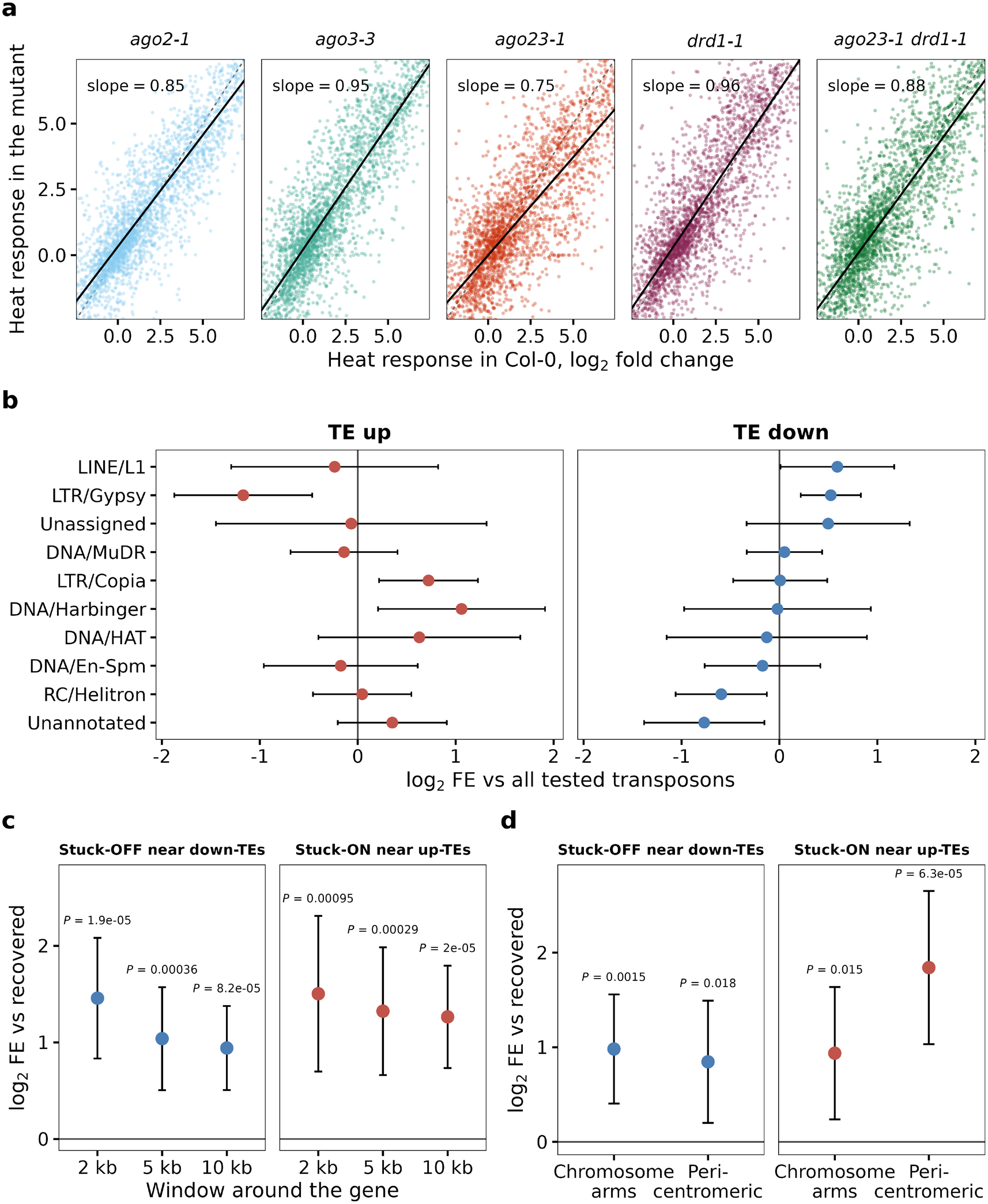
Supporting analyses for the TE results. **a**, Per-TE heat response in each mutant against the heat response in Col-0, *n* = 3,492 expressed TEs, defined as at least 5 normalized counts in at least 4 libraries. The slope is 0.75 in *ago23-1* against 0.85 in *ago2-1* and 0.95 in *ago3-3*. **b**, Fold enrichment against all testable TEs for being upregulated or downregulated in *ago23-1* at recovery, by TE superfamily. LTR/Gypsy elements are depleted among upregulated TEs (0.44-fold, *P* = 3.4 × 10^−4^) and enriched among downregulated ones (1.44-fold, *P* = 0.002), while LTR/Copia (1.65-fold) and DNA/Harbinger (2.08-fold) are enriched among the upregulated. Superfamilies with fewer than 50 tested elements are pooled and not drawn. **c**, Distance effects on the interaction between gene class and TE association. Both contrasts hold at every window and are strongest at 2 kb. **d**, Enrichment for a nearby TE moving in the same direction, run separately on genes within 4.5 Mb of a centromere and on genes on the chromosome arms. Stuck-off genes survive this compartment control but not the readthrough control; only stuck-on genes pass both. Fisher; Wald intervals on log fold enrichment.

## References

1. Alexa, A., Rahnenführer, J. & Lengauer, T. Improved scoring of functional groups from gene expression data by decorrelating GO graph structure. Bioinformatics 22, 1600–1607 (2006). doi:10.1093/bioinformatics/btl140.

2. Ando, S., Jaskiewicz, M., Mochizuki, S., Koseki, S., Miyashita, S., Takahashi, H. & Conrath, U. Priming for enhanced ARGONAUTE2 activation accompanies induced resistance to cucumber mosaic virus in Arabidopsis thaliana. Molecular Plant Pathology 22, 19–30 (2021). doi:10.1111/mpp.13005.

3. Buckberry, S., Liu, X., Poppe, D., Tan, J. P., Sun, G., Chen, J., Nguyen, T. V., de Mendoza, A., Pflueger, J., Frazer, T., Vargas-Landín, D. B., Paynter, J. M., Smits, N., Liu, N., Ouyang, J. F., Rossello, F. J., Chy, H. S., Rackham, O. J. L., Laslett, A. L., Breen, J., Faulkner, G. J., Nefzger, C. M., Polo, J. M. & Lister, R. Transient naive reprogramming corrects hiPS cells functionally and epigenetically. Nature 620, 863–872 (2023). doi:10.1038/s41586-023-06424-7.

4. Bäurle, I. & Trindade, I. Chromatin regulation of somatic abiotic stress memory. Journal of Experimental Botany 71, 5269–5279 (2020). doi:10.1093/jxb/eraa098.

5. Catoni, M., Tsang, J. M., Greco, A. P. & Zabet, N. R. DMRcaller: a versatile R/Bioconductor package for detection and visualization of differentially methylated regions in CpG and non-CpG contexts. Nucleic Acids Res 46, e114 (2018). doi:10.1093/nar/gky602.

6. Danecek, P., Bonfield, J. K., Liddle, J., Marshall, J., Ohan, V., Pollard, M. O., Whitwham, A., Keane, T., McCarthy, S. A., Davies, R. M. & Li, H. Twelve years of SAMtools and BCFtools. Gigascience 10, giab008 (2021). doi:10.1093/gigascience/giab008.

7. Deneweth, J., Van de Peer, Y. & Vermeirssen, V. Nearby transposable elements impact plant stress gene regulatory networks: a meta-analysis in A. thaliana and S. lycopersicum. BMC Genomics 23, 18 (2022). doi:10.1186/s12864-021-08215-8.

8. Dobin, A., Davis, C. A., Schlesinger, F., Drenkow, J., Zaleski, C., Jha, S., Batut, P., Chaisson, M. & Gingeras, T. R. STAR: ultrafast universal RNA-seq aligner. Bioinformatics 29, 15–21 (2013). doi:10.1093/bioinformatics/bts635.

9. Du, J., Zhong, X., Bernatavichute, Y. V., Stroud, H., Feng, S., Caro, E., Vashisht, A. A., Terragni, J., Chin, H. G., Tu, A., Hetzel, J., Wohlschlegel, J. A., Pradhan, S., Patel, D. J. & Jacobsen, S. E. Dual Binding of Chromomethylase Domains to H3K9me2-Containing Nucleosomes Directs DNA Methylation in Plants. Cell 151, 167–180 (2012). doi:10.1016/j.cell.2012.07.034.

10. Frank, F., Hauver, J., Sonenberg, N. & Nagar, B. Arabidopsis Argonaute MID domains use their nucleotide specificity loop to sort small RNAs. EMBO J 31, 3588–3595 (2012). doi:10.1038/emboj.2012.204.

11. Greenberg, M. V., Ausin, I., Chan, S. W., Cokus, S. J., Cuperus, J. T., Feng, S., Law, J. A., Chu, C., Pellegrini, M., Carrington, J. C. & Jacobsen, S. E. Identification of genes required for de novo DNA methylation in Arabidopsis. Epigenetics 6, 344–354 (2011). doi:10.4161/epi.6.3.14242.

12. Harvey, J. J. W., Lewsey, M. G., Patel, K., Westwood, J., Heimstädt, S., Carr, J. P. & Baulcombe, D. C. An antiviral defense role of AGO2 in plants. PLoS One 6, e14639 (2011). doi:10.1371/journal.pone.0014639.

13. Havecker, E. R., Wallbridge, L. M., Hardcastle, T. J., Bush, M. S., Kelly, K. A., Dunn, R. M., Schwach, F., Doonan, J. H. & Baulcombe, D. C. The Arabidopsis RNA-Directed DNA Methylation Argonautes Functionally Diverge Based on Their Expression and Interaction with Target Loci. The Plant Cell 22, 321–334 (2010). doi:10.1105/tpc.109.072199.

14. Hayashi, Y., Takehira, K., Nozawa, K., Suzuki, T., Masuta, Y., Kato, A. & Ito, H. ONSEN shows different transposition activities in RdDM pathway mutants. Genes & Genetic Systems 95, 183–190 (2020). doi:10.1266/ggs.20-00019.

15. He, J., Jiang, Z., Gao, L., You, C., Ma, X., Wang, X., Xu, X., Mo, B., Chen, X. & Liu, L. Genome-Wide Transcript and Small RNA Profiling Reveals Transcriptomic Responses to Heat Stress. Plant Physiology 181, 609–629 (2019). doi:10.1104/pp.19.00403.

16. Hollister, J. D. & Gaut, B. S. Epigenetic silencing of transposable elements: A trade-off between reduced transposition and deleterious effects on neighboring gene expression. Genome Research 19, 1419–1428 (2009). doi:10.1101/gr.091678.109.

17. Huettel, B., Kanno, T., Daxinger, L., Aufsatz, W., Matzke, A. J. & Matzke, M. Endogenous targets of RNA-directed DNA methylation and Pol IV in Arabidopsis. EMBO J 25, 2828–2836 (2006). doi:10.1038/sj.emboj.7601150.

18. Jackson, J. P., Lindroth, A. M., Cao, X. & Jacobsen, S. E. Control of CpNpG DNA methylation by the KRYPTONITE histone H3 methyltransferase. Nature 416, 556–560 (2002). doi:10.1038/nature731.

19. Johnson, N. R., Yeoh, J. M., Coruh, C. & Axtell, M. J. Improved placement of multi-mapping small RNAs. G3 (Bethesda) 6, 2103–2111 (2016). doi:10.1534/g3.116.030452.

20. Jullien, P. E., Grob, S., Marchais, A., Pumplin, N., Chevalier, C., Bonnet, D. M. V., Otto, C., Schott, G. & Voinnet, O. Functional characterization of Arabidopsis ARGONAUTE 3 in reproductive tissues. Plant J 103, 1796–1809 (2020). doi:10.1111/tpj.14868.

21. Kanno, T., Mette, M., Kreil, D. P., Aufsatz, W., Matzke, M. & Matzke, A. J. Involvement of putative SNF2 chromatin remodeling protein DRD1 in RNA-directed DNA methylation. Curr Biol 14, 801–805 (2004). doi:10.1016/j.cub.2004.04.037.

22. Langmead, B. & Salzberg, S. L. Fast gapped-read alignment with Bowtie 2. Nat Methods 9, 357–359 (2012). doi:10.1038/nmeth.1923.

23. Law, J. A. & Jacobsen, S. E. Establishing, maintaining and modifying DNA methylation patterns in plants and animals. Nature Reviews Genetics 11, 204–220 (2010). doi:10.1038/nrg2719.

24. Lawrence, M., Gentleman, R. & Carey, V. rtracklayer: an R package for interfacing with genome browsers. Bioinformatics 25, 1841–1842 (2009). doi:10.1093/bioinformatics/btp328.

25. Lawrence, M., Huber, W., Pagès, H., Aboyoun, P., Carlson, M., Gentleman, R., Morgan, M. T. & Carey, V. J. Software for computing and annotating genomic ranges. PLoS Comput Biol 9, e1003118 (2013). doi:10.1371/journal.pcbi.1003118.

26. Liao, Y., Smyth, G. K. & Shi, W. featureCounts: an efficient general purpose program for assigning sequence reads to genomic features. Bioinformatics 30, 923–930 (2014). doi:10.1093/bioinformatics/btt656.

27. Lippman, Z., Gendrel, A.-V., Black, M., Vaughn, M. W., Dedhia, N., Richard McCombie, W., Lavine, K., Mittal, V., May, B., Kasschau, K. D., Carrington, J. C., Doerge, R. W., Colot, V. & Martienssen, R. Role of transposable elements in heterochromatin and epigenetic control. Nature 430, 471–476 (2004). doi:10.1038/nature02651.

28. Liu, S., de Jonge, J., Trejo-Arellano, M. S., Santos-González, J., Köhler, C. & Hennig, L. Role of H1 and DNA methylation in selective regulation of transposable elements during heat stress. New Phytol 229, 2238–2250 (2021). doi:10.1111/nph.17018.

29. Liu, Y., Feng, L., Wang, C., Yan, W., Linghu, Q., Tan, H., Pan, Y., Yan, S., Zhai, J., Du, J. & Guo, H. Molecular basis of plant DCL4 action that outcompetes DCL2. Nature Plants 12, 556–570 (2026). doi:10.1038/s41477-026-02243-6.

30. Lobbes, D., Rallapalli, G., Schmidt, D. D., Martin, C. & Clarke, J. SERRATE: a new player on the plant microRNA scene. EMBO Rep 7, 1052–1058 (2006). doi:10.1038/sj.embor.7400806.

31. Love, M. I., Huber, W. & Anders, S. Moderated estimation of fold change and dispersion for RNA-seq data with DESeq2. Genome Biol 15, 550 (2014). doi:10.1186/s13059-014-0550-8.

32. Lämke, J. & Bäurle, I. Epigenetic and chromatin-based mechanisms in environmental stress adaptation and stress memory in plants. Genome Biology 18, 124 (2017). doi:10.1186/s13059-017-1263-6.

33. Martin, M. Cutadapt removes adapter sequences from high-throughput sequencing reads. EMBnet J 17, 10–12 (2011). doi:10.14806/ej.17.1.200.

34. Martín-Merchán, A., Moro, B., Bouet, A. & Bologna, N. G. Domain organization, expression, subcellular localization, and biological roles of ARGONAUTE proteins in Arabidopsis. J Exp Bot 74, 2374–2388 (2023). doi:10.1093/jxb/erad030.

35. Matzke, M. A. & Mosher, R. A. RNA-directed DNA methylation: an epigenetic pathway of increasing complexity. Nature Reviews Genetics 15, 394–408 (2014). doi:10.1038/nrg3683.

36. McClintock, B. The significance of responses of the genome to challenge. Science 226, 792–801 (1984). doi:10.1126/science.15739260.

37. Mi, S., Cai, T., Hu, Y., Chen, Y., Hodges, E., Ni, F., Wu, L., Li, S., Zhou, H., Long, C., Chen, S., Hannon, G. J. & Qi, Y. Sorting of Small RNAs into Arabidopsis Argonaute Complexes Is Directed by the 5′ Terminal Nucleotide. Cell 133, 116–127 (2008). doi:10.1016/j.cell.2008.02.034.

38. Mirlohi, S., Schott, G., Imboden, A. & Voinnet, O. An AGO10:miR165/6 module regulates meristem activity and xylem development in the Arabidopsis root. The EMBO Journal 43, 1843–1869 (2024). doi:10.1038/s44318-024-00071-y.

39. Nguyen, V. H., Mittelsten Scheid, O. & Gutzat, R. Heat stress response and transposon control in plant shoot stem cells. Plant Physiology 197, kiaf110 (2025). doi:10.1093/plphys/kiaf110.

40. Oliver, C. & Martinez, G. Accumulation dynamics of ARGONAUTE proteins during meiosis in Arabidopsis. Plant Reproduction 35, 153–160 (2022). doi:10.1007/s00497-021-00434-z.

41. Olmedo-Monfil, V., Durán-Figueroa, N., Arteaga-Vázquez, M., Demesa-Arévalo, E., Autran, D., Grimanelli, D., Slotkin, R. K., Martienssen, R. A. & Vielle-Calzada, J.-P. Control of female gamete formation by a small RNA pathway in Arabidopsis. Nature 464, 628–632 (2010). doi:10.1038/nature08828.

42. Pecinka, A., Dinh, H. Q., Baubec, T., Rosa, M., Lettner, N. & Scheid, O. M. Epigenetic regulation of repetitive elements is attenuated by prolonged heat stress in Arabidopsis. The Plant Cell 22, 3118–3129 (2010). doi:10.1105/tpc.110.078493.

43. Pontier, D., Picart, C., Roudier, F., Garcia, D., Lahmy, S., Azevedo, J., Alart, E., Laudié, M., Karlowski, W. M., Cooke, R., Colot, V., Voinnet, O. & Lagrange, T. NERD, a plant-specific GW protein, defines an additional RNAi-dependent chromatin-based pathway in Arabidopsis. Mol Cell 48, 121–132 (2012). doi:10.1016/j.molcel.2012.07.027.

44. Quadrana, L. & Henderson, I. R. The natural history of transposons in plant pangenomes and panepigenomes. Current Opinion in Plant Biology 88, 102818 (2025). doi:10.1016/j.pbi.2025.102818.

45. Raingeval, M., Leduque, B., Baduel, P., Edera, A., Roux, F., Colot, V. & Quadrana, L. Retrotransposon-driven environmental regulation of FLC leads to adaptive response to herbicide. Nature Plants 10, 1672–1681 (2024). doi:10.1038/s41477-024-01807-8.

46. Ramírez, F., Ryan, D. P., Grüning, B., Bhardwaj, V., Kilpert, F., Richter, A. S., Heyne, S., Dündar, F. & Manke, T. deepTools2: a next generation web server for deep-sequencing data analysis. Nucleic Acids Res 44, W160–W165 (2016). doi:10.1093/nar/gkw257.

47. Robinson, M. D., McCarthy, D. J. & Smyth, G. K. edgeR: a Bioconductor package for differential expression analysis of digital gene expression data. Bioinformatics 26, 139–140 (2010). doi:10.1093/bioinformatics/btp616.

48. Rodríguez-Leal, D., Lemmon, Z. H., Man, J., Bartlett, M. E. & Lippman, Z. B. Engineering quantitative trait variation for crop improvement by genome editing. Cell 171, 470–480.e8 (2017). doi:10.1016/j.cell.2017.08.030.

49. Sayols, S. rrvgo: a Bioconductor package for interpreting lists of Gene Ontology terms. microPubl Biol (2023). doi:10.17912/micropub.biology.000811.

50. Sedaghatmehr, M., Stüwe, B., Mueller-Roeber, B. & Balazadeh, S. Heat shock factor HSFA2 fine-tunes resetting of thermomemory via plastidic metalloprotease FtsH6. Journal of Experimental Botany 73, 6394–6404 (2022). doi:10.1093/jxb/erac257.

51. Shahid, S. & Axtell, M. J. Identification and annotation of small RNA genes using ShortStack. Methods 67, 20–27 (2014). doi:10.1016/j.ymeth.2013.10.004.

52. Stroud, H., Do, T., Du, J., Zhong, X., Feng, S., Johnson, L., Patel, D. J. & Jacobsen, S. E. Non-CG methylation patterns shape the epigenetic landscape in Arabidopsis. Nature Structural & Molecular Biology 21, 64–72 (2014). doi:10.1038/nsmb.2735.

53. Tittel-Elmer, M., Bucher, E., Broger, L., Mathieu, O., Paszkowski, J. & Vaillant, I. Stress-Induced Activation of Heterochromatic Transcription. PLoS Genetics 6, e1001175 (2010). doi:10.1371/journal.pgen.1001175.

54. Vaucheret, H. & Voinnet, O. The plant siRNA landscape. The Plant Cell 36, 246–275 (2024). doi:10.1093/plcell/koad253.

55. Wang, X.-B., Jovel, J., Udomporn, P., Wang, Y., Wu, Q., Li, W.-X., Gasciolli, V., Vaucheret, H. & Ding, S.-W. The 21-nucleotide, but not 22-nucleotide, viral secondary small interfering RNAs direct potent antiviral defense by two cooperative Argonautes in Arabidopsis thaliana. Plant Cell 23, 1625–1638 (2011). doi:10.1105/tpc.110.082305.

56. Wang, F., Huang, H.-Y., Huang, J., Singh, J. & Pikaard, C. S. Enzymatic reactions of AGO4 in RNA-directed DNA methylation: siRNA duplex loading, passenger strand elimination, target RNA slicing, and sliced target retention. Genes & Development 37, 103–118 (2023). doi:10.1101/gad.350240.122.

57. Wei, W., Ba, Z., Gao, M., Wu, Y., Ma, Y., Amiard, S., White, C. I., Rendtlew Danielsen, J. M., Yang, Y.-G. & Qi, Y. A Role for Small RNAs in DNA Double-Strand Break Repair. Cell 149, 101–112 (2012). doi:10.1016/j.cell.2012.03.002.

58. Wu, J., Yang, Z., Wang, Y., Zheng, L., Ye, R., Ji, Y., Zhao, S., Ji, S., Liu, R., Xu, L., Zheng, H., Zhou, Y., Zhang, X., Cao, X., Xie, L., Wu, Z., Qi, Y. & Li, Y. Viral-inducible Argonaute18 confers broad-spectrum virus resistance in rice by sequestering a host microRNA. eLife 4, e05733 (2015). doi:10.7554/eLife.05733.

59. Wu, H., Li, B., Iwakawa, H.-o., Pan, Y., Tang, X., Ling-hu, Q., Liu, Y., Sheng, S., Feng, L., Zhang, H., Zhang, X., Tang, Z., Xia, X., Zhai, J. & Guo, H. Plant 22-nt siRNAs mediate translational repression and stress adaptation. Nature 581, 89–93 (2020). doi:10.1038/s41586-020-2231-y.

60. Xie, Z., Johansen, L. K., Gustafson, A. M., Kasschau, K. D., Lellis, A. D., Zilberman, D., Jacobsen, S. E. & Carrington, J. C. Genetic and functional diversification of small RNA pathways in plants. PLoS Biol 2, E104 (2004). doi:10.1371/journal.pbio.0020104.

61. Yang, F., Sun, Y., Du, X., Chu, Z., Zhong, X. & Chen, X. Plant-specific histone deacetylasesassociate with ARGONAUTE4 to promote heterochromatin stabilization and plant heat tolerance. New Phytologist 238, 252–269 (2023). doi:10.1111/nph.18729.

62. Ye, R., Wang, W., Iki, T., Liu, C., Wu, Y., Ishikawa, M., Zhou, X. & Qi, Y. Cytoplasmic Assembly and Selective Nuclear Import of Arabidopsis ARGONAUTE4/siRNA Complexes. Molecular Cell 46, 859–870 (2012). doi:10.1016/j.molcel.2012.04.013.

63. Zemach, A., Kim, M. Y., Hsieh, P.-H., Coleman-Derr, D., Eshed-Williams, L., Thao, K., Harmer, S. L. & Zilberman, D. The Arabidopsis Nucleosome Remodeler DDM1 Allows DNA Methyltransferases to Access H1-Containing Heterochromatin. Cell 153, 193–205 (2013). doi:10.1016/j.cell.2013.02.033.

64. Zhang, X., Zhao, H., Gao, S., Wang, W.-C., Katiyar-Agarwal, S., Huang, H.-D., Raikhel, N. & Jin, H. Arabidopsis Argonaute 2 Regulates Innate Immunity via miRNA393*-Mediated Silencing of a Golgi-Localized SNARE Gene, MEMB12. Molecular Cell 42, 356-366 (2011). doi:10.1016/j.molcel.2011.04.010.

65. Zhang, Z., Liu, X., Guo, X., Wang, X.-J. & Zhang, X. Arabidopsis AGO3 predominantly recruits 24-nt small RNAs to regulate epigenetic silencing. Nature Plants 2, 16049 (2016). doi:10.1038/nplants.2016.49.

66. Zheng, X., Zhu, J., Kapoor, A. & Zhu, J. Role of Arabidopsis AGO6 in siRNA accumulation, DNA methylation and transcriptional gene silencing. EMBO J 26, 1691–1701 (2007). doi:10.1038/sj.emboj.7601603.

67. Zhong, S.-H., Liu, J.-Z., Jin, H., Lin, L., Li, Q., Chen, Y., Yuan, Y.-X., Wang, Z.-Y., Huang, H., Qi, Y.-J., Chen, X.-Y., Vaucheret, H., Chory, J., Li, J. & He, Z.-H. Warm temperatures induce transgenerational epigenetic release of RNA silencing by inhibiting siRNA biogenesis in Arabidopsis. Proceedings of the National Academy of Sciences 110, 9171–9176 (2013). doi:10.1073/pnas.1219655110.

68. Zhu, H., Hu, F., Wang, R., Zhou, X., Sze, S.-H., Liou, L. W., Barefoot, A., Dickman, M. & Zhang, X. Arabidopsis Argonaute10 Specifically Sequesters miR166/165 to Regulate Shoot Apical Meristem Development. Cell 145, 242–256 (2011). doi:10.1016/j.cell.2011.03.024.

69. Zhu, A., Ibrahim, J. G. & Love, M. I. Heavy-tailed prior distributions for sequence count data. Bioinformatics 35, 2084–2092 (2019). doi:10.1093/bioinformatics/bty895.

